# Comparative anatomy and histology of the anal-fin musculature in zebrafish and goldfish

**DOI:** 10.64898/2026.11.30.770133

**Authors:** Ing-Jia Li, Chen-Yi Wang, Gembu Abe, Kinya G. Ota

**Affiliations:** Laboratory of Aquatic Zoology, Marine Research Station, Institute of Cellular and Organismic Biology, Academia Sinica, Yilan 26242, Taiwan. E-mail: (Li); (Wang); (Ota); Division of Developmental Biology, Department of Functional Morphology, School of Life Science, Faculty of Medicine, Tottori University, Nishi-cho 86, Yonago 683-8503, Japan. E-mail: (Abe)

**Keywords:** Median fins, Comparative myology, Musculoskeletal evolution, Regional differentiation, Cypriniformes

## Abstract

Fish fins are important to locomotion and postural control, displaying extensive morphological diversity. Their functional and taxonomic importance has motivated extensive anatomical and morphological studies, but descriptions of anal-fin musculature remain limited despite the diversity of its external form. This paucity of information limits our understanding of how muscle organization and histological features vary with external anal-fin morphology. Here, we examined the anal-fin musculature of zebrafish (*Danio rerio*) and compared it with that of goldfish (*Carassius auratus*) using stereomicroscopic dissection and immunohistochemistry with F59, an antibody used to label slow (red) muscle fibers. In zebrafish, muscle units with similar erector-depressor-inclinator arrangements were repeated along the anteroposterior axis. Goldfish shared this three-component organization in the middle region of the fin but differed at the anterior and posterior ends. Anteriorly, no distinct inclinator was identified around the first two radial units, including the conspicuously stout second fin ray and its enlarged supporting radial. A distinguishable inclinator appeared from approximately the third radial posteriorly. At the posterior end, boundaries among the erector, depressor, and inclinator became less distinct, with increasing continuity between adjacent muscle regions. F59 immunostaining revealed prominent slow muscle fibers laterally in the zebrafish inclinator, whereas such fibers were not evident in the goldfish inclinator despite clear labeling in the erector and depressor. Thus, although goldfish and zebrafish shared the basic anal-fin muscle organization, goldfish exhibited regional modifications in muscle arrangement and boundaries, together with a different distribution of slow muscle fibers, suggesting that both anatomical and histological characteristics may have changed during evolution. In goldfish, these features may reflect a functional shift toward erecting and supporting the robust anterior fin ray, with a reduced contribution to sustained lateral fin movements. These findings provide a basis for understanding the evolutionary variability of anal-fin musculature within a conserved basic muscular framework.

## BACKGROUND

The anal fin is one of the median fins of fishes and plays an important role in postural control and the regulation of locomotion, together with the dorsal and caudal fins (Standen and Lauder 2005, 2007). Anal fins also exhibit considerable interspecific variation in their position, size, and morphology (e.g., Nelson et al. 2016; Larouche et al. 2018; Davis et al. 2025; Satterfield et al. 2025). Accordingly, their external morphology, fin rays, supporting skeletal elements, and locomotor functions have been investigated in various fishes from taxonomic, comparative morphological, and functional perspectives (Shinohara 1994; Mabee et al. 2002; Standen and Lauder 2005; Charest et al. 2023). These studies have revealed that, among the median fins, the dorsal and anal fins share a common basic organization of fin rays, supporting skeletal elements, and associated musculature in many ray-finned fishes, despite their different positions on the dorsal and ventral sides of the body axis, respectively (Mabee et al. 2002; Huysentruyt et al. 2007; Siomava and Diogo 2018; Siomava et al. 2020). For example, classical comparative anatomical studies described the dorsal and anal fins as consisting of serially repeated muscular units associated with fin rays and their supporting skeletal elements along the anteroposterior axis (Harrison 1895; Greene and Greene 1913; Winterbottom 1973). These muscular systems primarily comprise three components: the erector, depressor, and inclinator muscles (Greene and Greene 1913; Winterbottom 1973). More recent studies of zebrafish have also confirmed the presence of these three muscular components as basic organizational units in both the dorsal and anal fins and have provided detailed descriptions of their development (Siomava and Diogo 2018; Siomava et al. 2018). Thus, the dorsal and anal fins share a fundamentally conserved muscular organization, providing an opportunity to investigate how median-fin morphology has been modified during evolution while retaining its basic musculoskeletal architecture.

Despite these anatomical similarities, the dorsal and anal fins have not received equal research attention. Studies of the dorsal fin have examined not only its muscular anatomy but also its innervation, muscle activity, and locomotor functions. For example, the relationship between dorsal-fin muscle activity and swimming behavior has been investigated in bluegill (Jayne et al. 1996), while the arrangement and motor innervation of dorsal-fin muscles have been described in detail in zebrafish (Schneider and Sulner 2006). Furthermore, particularly detailed investigations of the dorsal-fin musculoskeletal system have been conducted in fishes that use this fin as a major locomotor organ, such as seahorses (Consi et al. 2001). Important studies of the anal fin also exist. For instance, Raven (1939) documented substantial variation in anal-fin musculature among lineages through comparative anatomical investigations of triggerfishes, porcupinefishes, and ocean sunfishes. In bluegill, the locomotor functions and fin-ray movements of the dorsal and anal fins have also been investigated, together with comparisons of their musculoskeletal morphology (Standen and Lauder 2005; Chadwell et al. 2012; Chadwell and Ashley-Ross 2012). Nevertheless, despite these studies, anatomical knowledge of anal-fin musculature remains largely restricted to particular taxonomic groups, and information allowing detailed comparisons of the arrangement, boundaries, and continuity of individual muscles across diverse fishes is still limited (Siomava and Diogo 2018; Siomava et al. 2020). Indeed, even in zebrafish (*Danio rerio*), one of the most widely used model organisms, a systematic anatomical description of the adult anal-fin musculature was published only relatively recently (Siomava and Diogo 2018). The reasons for this uneven research attention remain unclear, leaving substantial gaps in our comparative anatomical knowledge of anal-fin musculature. In other words, although dorsal-fin musculature has been extensively investigated from anatomical, physiological, and neurobiological perspectives (Jayne et al. 1996; Consi et al. 2001; Schneider and Sulner 2006), our understanding of anal-fin musculature remains far less developed (Siomava and Diogo 2018; Siomava et al. 2020).

This lack of detailed anatomical knowledge of anal-fin musculature also applies to the goldfish (*Carassius auratus*), a familiar and widely used experimental organism. Goldfish fin morphology has attracted scientific attention for a long time, partly because of the extensive history of selective breeding for ornamental purposes (e.g. Ota and Abe 2016; Ota 2021). In particular, twin-tail goldfish varieties may exhibit bilateral separation of not only the caudal fin but also the anal fin. This unusual morphology has been the subject of comparative morphological and developmental studies since the late nineteenth century (Watase 1887; Storch 1911; Matsui 1933). Subsequent studies have also provided detailed descriptions of the development of the anal fin and its supporting skeletal elements in twin-tail goldfish (Li et al. 2019). In addition, Storch (1911) and Kuznetsov (2007) provided anatomical descriptions of the anal-fin musculature of goldfish. However, these studies left several aspects of the organization of individual muscles and their spatial relationships insufficiently resolved. Thus, despite the long history of research on goldfish and their widespread use across various biological disciplines, considerable gaps remain in our understanding of the detailed anatomical organization of their anal-fin musculature.

These gaps in anatomical knowledge of goldfish anal-fin musculature also present difficulties for understanding evolutionary changes in the musculoskeletal system through comparisons with related species. This limitation becomes particularly apparent when comparing goldfish with zebrafish. The two species are relatively closely related members of the order Cypriniformes. Nevertheless, their anal fins differ conspicuously in size, shape, and fin-ray number. Furthermore, the two species are known to differ in the sequence of fin-ray appearance between the dorsal and anal fins during development, raising additional questions about their morphological diversification (Li et al. 2015). These differences in external morphology and developmental sequence suggest the possibility that modifications have also occurred in the internal organization of their otherwise fundamentally similar muscular systems. Comparing the anal-fin musculature of these two species may also provide insights into how musculoskeletal systems can change under different locomotor demands and ecological conditions.

However, as noted above, the anatomical organization of goldfish anal-fin musculature remains insufficiently documented, and detailed comparisons with zebrafish have not been conducted. Consequently, fundamental questions remain unresolved regarding the extent to which the two species retain a common muscular organization and what morphological or histological differences may exist between them. Thus, although goldfish and zebrafish have long histories of scientific investigation and represent useful comparative models for examining musculoskeletal evolution, our knowledge of the similarities and differences in their anal-fin musculature remains limited.

To address these gaps in knowledge and clarify the structural similarities and differences in anal-fin musculature between the two species, comparisons of gross muscular anatomy are essential but insufficient on their own. Detailed investigations of the boundaries and continuity between adjacent muscles, their spatial relationships with supporting skeletal elements, and the histological characteristics of muscle fibers are also necessary. In our previous study, we used immunohistochemistry with the F59 antibody, which labels slow (red) muscle fibers, to examine the caudal-fin musculature of goldfish and demonstrated that the spatial distribution of muscle fibers provides useful information for understanding the internal organization of muscular systems and the spatial relationships between neighboring muscles (Ota et al. 2025). Combining this immunohistochemical approach with gross anatomical dissection allows a more detailed examination of muscle boundaries and continuity that are difficult to distinguish through gross anatomical observations alone. Therefore, applying these methods to a comparative investigation of goldfish and zebrafish anal-fin musculature is expected to reveal structural and histological features that have not been sufficiently resolved in previous anatomical studies and to provide new insights into evolutionary changes in their musculoskeletal systems.

In the present study, we examined the anal-fin musculature of goldfish in detail and used zebrafish as a comparative reference to identify the basic muscular organization shared by the two species and their respective morphological and histological characteristics. In particular, we focused on the arrangement and continuity of the erector, depressor, and inclinator muscles, their relationships with supporting skeletal elements, and the distribution of slow muscle fibers, examining how these features vary along the anteroposterior axis of the anal fin. Through these comparisons, we aimed to clarify the extent to which the organization of a fundamentally conserved median-fin muscular system can vary between relatively closely related fishes and to discuss the evolutionary relationships between external fin morphology and the underlying musculoskeletal system.

## MATERIALS AND METHODS

### Goldfish and zebrafish

Goldfish and zebrafish used in this study were maintained at the Yilan Marine Research Station, Institute of Cellular and Organismic Biology, Academia Sinica, Taiwan. The goldfish specimens were derived from a laboratory-maintained strain of single-tail common goldfish originally purchased from a local ornamental fish distributor in Yilan County, Taiwan. The goldfish used in this study were genotyped at the *chdA* (or *chdS*) locus and confirmed to be homozygous for the wild-type allele (*chdA*^wt/wt^) (Abe et al., 2014). The zebrafish specimens were obtained from multiple sources, including our laboratory-maintained population and fish purchased directly from local ornamental fish distributors. The laboratory population was established using fish from different strains and sources to maintain genetic diversity. The individual identification numbers of all specimens examined in this study are provided in Supplementary Table S1.

### Anatomical observations

Goldfish and zebrafish were deeply anesthetized with MS-222. Dissections were performed after confirming the absence of vital signs. The anal-fin musculature of zebrafish was examined by dissection under a stereomicroscope using fresh specimens briefly treated with 70% ethanol. Goldfish were initially dissected in the fresh condition. Because the boundaries between adjacent muscles were difficult to distinguish in fresh preparations, the dissected goldfish specimens were subsequently immersed in 70% ethanol overnight and further examined to improve visualization of individual muscle boundaries, following the general approach of Siomava and Diogo (2018). Gross anatomical observations were documented using an SZ61 stereomicroscope equipped with an SC50 digital camera (Olympus, Japan) for magnified views, and an OM-D E-M1 Mark III digital camera equipped with a 30 mm macro lens for macroscopic views. Photographs were taken during dissection to document the arrangement of the anal-fin muscles and their relationships with the supporting skeletal elements.

### Immunohistochemistry and counterstaining

F59 immunohistochemistry was conducted based on the laboratory’s analysis of fin muscle-fiber distribution (Ota et al. 2025). Slides were heated at 65°C for more than 1 h, deparaffinized with Histo-Clear II (HS-202, National Diagnostics), and immersed in absolute ethanol. Endogenous peroxidase activity was blocked with 1% hydrogen peroxide in methanol for more than 1 h, followed by rehydration through an ethanol series. Sections were blocked with 3% skim milk in PBST for 1 h and incubated overnight at room temperature with F59 antibody (sc-32732, Santa Cruz Biotechnology) diluted 1:100 in SuperBlock Blocking Buffer in TBS (37535, Thermo Fisher Scientific). After five PBST washes of 3 min each, slides were incubated with goat anti-mouse IgG H&L secondary antibody (ab205719, Abcam; 1:1000) at room temperature for more than 4 h. At least three further PBST washes of 3 min each preceded signal detection with the Pierce Metal Enhanced DAB Substrate Kit (34065, Thermo Scientific).

For counterstaining, slides were immersed in 0.1% Alcian blue (A5268, Sigma) for 1 to 3 min, rinsed, and differentiated with 0.01% HCl in 70% ethanol for 1 min. Hematoxylin (MHS32, Sigma) was applied for 1 to 3 min, followed by 5% Giemsa (GS500, Sigma) in PBS for 15 min. Slides were rinsed in running water for approximately 5 min, differentiated in 80% ethanol for approximately 5 s, and washed in running water for another 30 min. Following dehydration and clearing in Lemosol A, sections were mounted with Entellan new (107961, Sigma-Aldrich).

### Microscopy and interpretation of serial sections

Histological sections were examined using a BX43 microscope equipped with a DP27 digital camera (Olympus, Japan). Regions of interest in the stained sections were digitally scanned using MVS Slide software (Microvisioneer). The resulting images were visually inspected across serial sections to examine the spatial relationships, boundaries, and continuity of individual anal-fin muscles.

### Anatomical terminology

The anal-fin muscles were identified based on their relative positions and anatomical relationships with the fin rays, proximal radials, and adjacent muscles, as observed through gross dissection and serial histological sections. The erector, depressor, and inclinator muscles were distinguished primarily by their positions relative to the fin rays and proximal radials. The anterior and posterior longitudinal muscles were identified based on their positions and attachments to adjacent muscular and skeletal structures. Muscle nomenclature followed Winterbottom (1973) and Siomava and Diogo (2018).

## RESULTS

### External morphology and fin-ray landmarks

The anal fins of the examined zebrafish and goldfish differed in external form and fin-ray number (Fig. 1). In zebrafish, 14 fin rays were recognized and numbered consecutively from anterior to posterior (Fig. 1A, B). In goldfish, eight externally recognizable fin-ray elements were numbered from anterior to posterior as fin ray 1-8 (Fig. 1C, D). The first ray was a pointed, unbranched element, whereas the second ray was conspicuously stouter and externally distinct from the more posterior rays (Fig. 1D). This second element corresponds to the structure previously described as a segmented fin spine in goldfish (Li et al. 2015) and provides a recognizable external landmark. Those rays posterior to the second element were segmented and branched. A very small spine-like element anterior to the ray 1 is also visible in previously published images of goldfish (Li et al. 2015), but this element was not included in the present numbering scheme. To provide a consistent positional reference for describing the internal skeletal and muscular organization, the eight externally recognizable fin-ray elements were therefore designated fin ray 1-8 (fr1-fr8) throughout this study.

**Figure 1.**
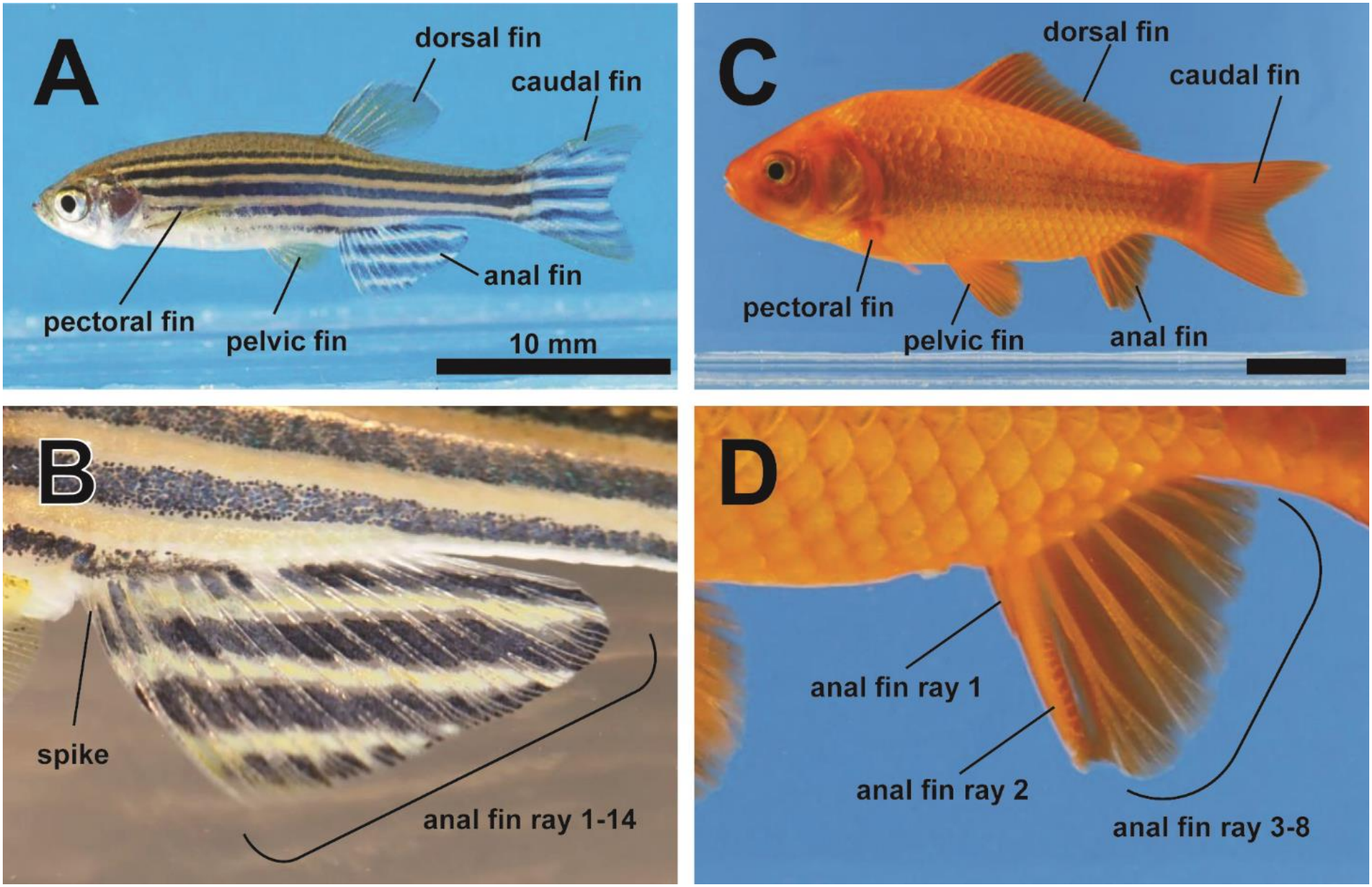
External morphology of zebrafish and goldfish. A: Whole body of Zebrafish. B: Magnified view of Zebrafish. C: Whole body of Goldfish. D: Magnified view of Goldfish

### Gross anatomy of zebrafish

To establish a reference for comparison with goldfish, we first examined the gross organization of the zebrafish anal-fin musculature in lateral view (Fig. 2A). The corresponding musculature elements are identified in Fig. 2B. Gross dissection revealed the basic organization described previously, with erector, depressor, and inclinator muscles arranged serially along the fin-ray units (Siomava and Diogo 2018). The erector and depressor could generally be identified without major difficulty under a stereomicroscope, and their overall arrangement was consistent with the previous anatomical description of zebrafish anal-fin musculature (Siomava and Diogo 2018).

**Figure 2.**
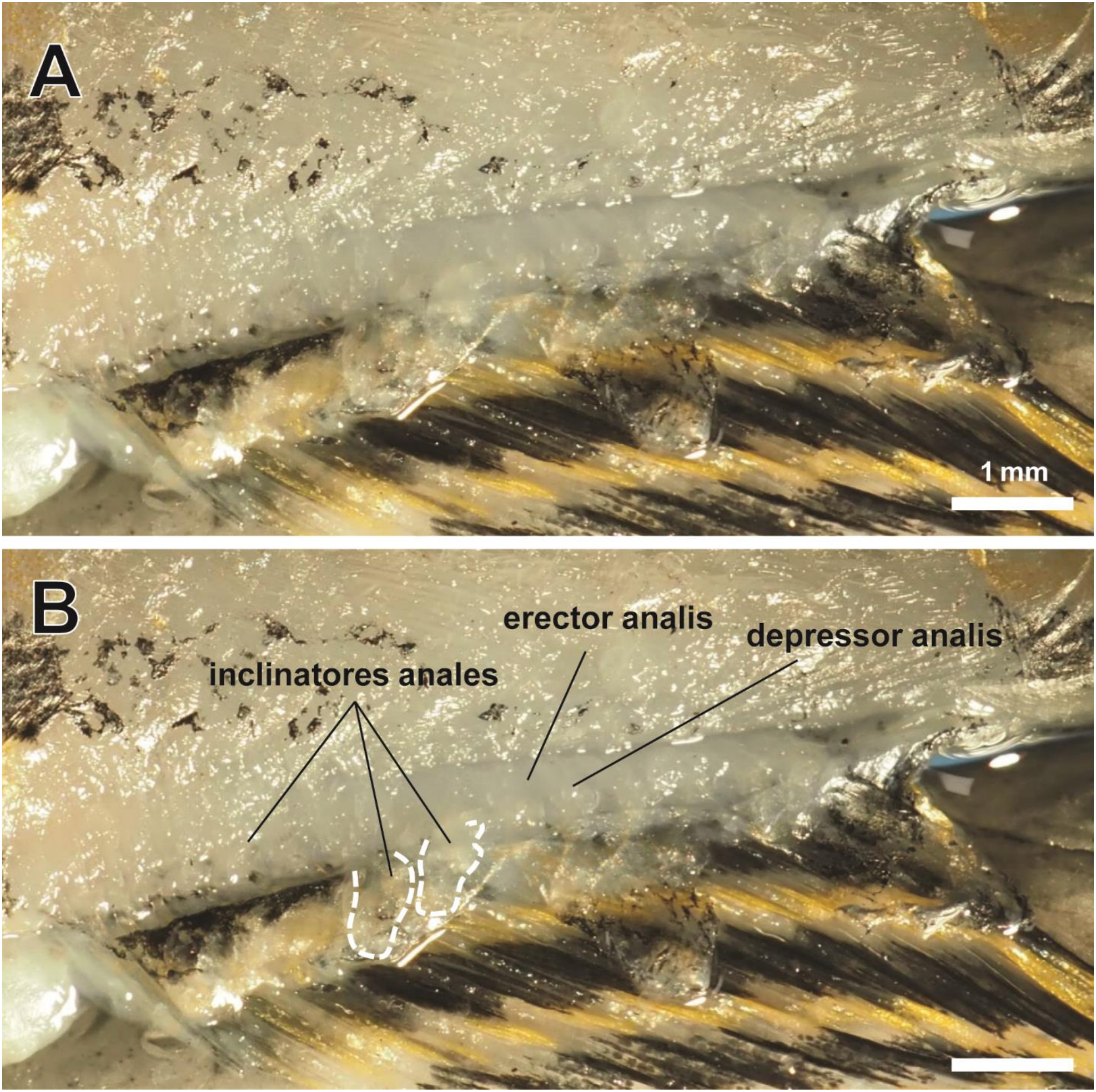
Gross anatomy zebrafish anal fin muscle A: Lateral view of the dissected anal-fin musculature of zebrafish without annotations. B: The same photograph as in A, with annotations indicating the identified muscles and skeletal elements. The inclinator muscle enclosed by a white dashed outline was accidentally detached and displaced from its original anatomical position during dissection.

The inclinator was more difficult to preserve and document because of its superficial position and close association with the skin (outlined by a white dashed line in Fig. 2B). During removal of the skin, part of the muscle frequently remained attached to it and was peeled away, although residual inclinator tissue could still be recognized in several regions and its position relative to the deeper erector and depressor muscles could be confirmed by direct observation.

A similar difficulty may have been encountered in previous studies, as suggested by the use of colored outlines to indicate the boundaries of some structures in published photographs (Siomava and Diogo 2018). In our preparations, the relatively translucent appearance of the muscles and associated skeletal elements also made some boundaries difficult to represent clearly in photographs (outlined by a white dashed line in Fig. 2B). Thus, although the inclinator could be identified during direct observation, its complete boundaries and relationships with the deeper muscles and skeletal elements could not always be clearly documented photographically.

### Gross anatomy of goldfish

To examine how the gross organization of the anal-fin musculature differs from that of zebrafish, we next dissected the goldfish anal fin from the lateral side. An unannotated view of the dissected preparation is shown in Fig. 3A, and the corresponding muscles and skeletal elements identified during dissection are indicated in Fig. 3B. At the anterior end of the anal fin, we identified the protractor analis (prot.ana in Fig. 3B). Posterior to the protractor, the erector and depressor muscles were visible along the anal-fin rays. The inclinators covered these muscles and extended posteriorly along the fin. At the posterior end of the anal fin, the retractor analis was also visible (ret.ana.d/v in Fig. 3B).

**Figure 3.**
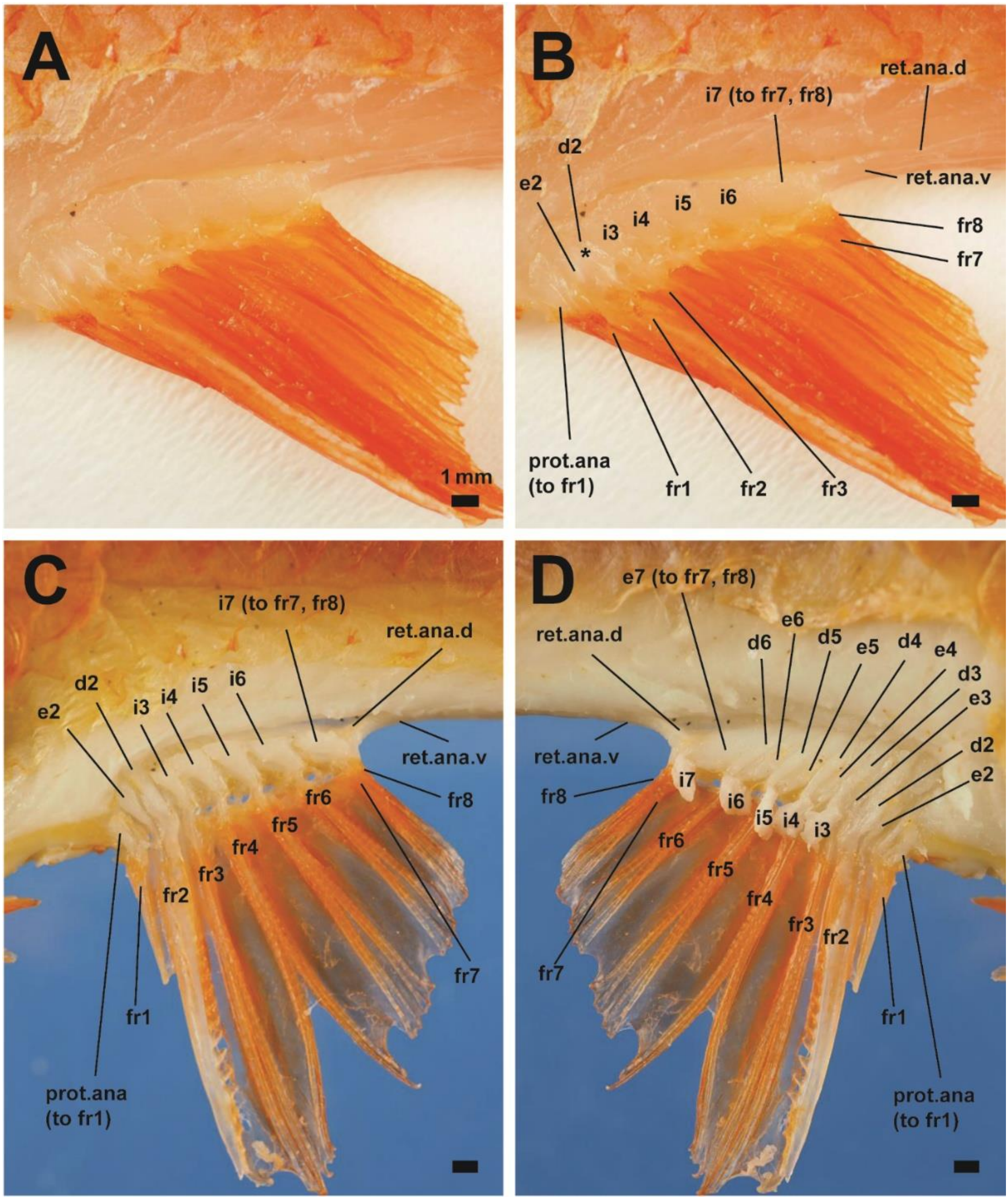
Gross anatomy of the anal-fin musculature in goldfish (*Carassius auratus*). A: Left lateral view of the dissected anal-fin musculature of goldfish before ethanol treatment, without annotations. B: The same photograph as in A, with annotations indicating the identified muscles and skeletal elements. C: Left lateral view of the same specimen after ethanol treatment, with annotations indicating the identified muscles and skeletal elements. D: Right lateral view of the same specimen after ethanol treatment and removal of part of the hypaxial musculature. The proximal portion of the inclinator was detached from the underlying tissues and reflected toward the fin rays, while its distal attachment to the fin rays was retained.

After ethanol fixation, the boundaries between adjacent muscles became more clearly visible, allowing the protractor analis, erector, depressor, inclinator, and retractor analis to be more distinguishable (Fig. 3C, D). The attachments of individual muscles to the anal-fin rays were also easier to identify. In particular, the erector associated with the second anal-fin ray became more clearly visible. In the fresh preparation (Fig. 3B), this muscle was largely obscured by the protractor analis and the depressor associated with the second anal-fin ray. In the ethanol-fixed preparation (Fig. 3C, D), its boundaries were more distinct, making it easier to identify. The eight fin rays defined above were associated with seven radials. Most fin rays were associated with individual radials, whereas fin ray 7 and 8 were both associated with the posterior-most, seventh radial (Fig. 3B-D).

After removal of part of the hypaxial musculature, the inclinator was partially detached from the surrounding muscle tissue to further examine the underlying musculature (Fig. 3D). The distal portion of the inclinator remained attached to the anal-fin rays, whereas its proximal portion was detached from the underlying tissues and reflected toward the fin rays, leaving the distal attachment intact. This manipulation exposed the underlying erector and depressor muscles more clearly, allowing the muscle components associated with anal-fin rays 3-8 to be distinguished.

From anterior to posterior, the erector associated with the third anal-fin ray was followed by the corresponding depressor. This arrangement, with an erector followed by a depressor, was repeated along fin rays 4-6. Posterior to the depressor associated with the sixth anal-fin ray, the erectors associated with the seventh and eighth anal-fin rays were observed. These erectors were followed posteriorly by the retractor analis (Fig. 3D).

Another conspicuous feature of the goldfish anal fin was the relative size of the anterior skeletal elements. In zebrafish, the fin rays were relatively uniform in size along the anteroposterior series (Fig. 2). In goldfish, by contrast, the second anal-fin ray was stouter than the neighboring rays (Fig. 3CD). This observation was consistent with previous studies documenting the enlargement of the second proximal radial and its associated fin ray in goldfish (Li et al., 2015, 2019). We also confirmed the enlargement of the second proximal radial in a cleared and stained skeletal preparation of goldfish (Supplementary Fig. S1). Although the second proximal radial was not directly visible in the present dissected preparations (Fig. 3), its position could be identified based on its association with the enlarged second fin ray, which served as a useful anatomical landmark.

A further difference was observed in the posterior retractor analis musculature. Siomava and Diogo (2018) described a single retractor analis in the posterior region of the zebrafish anal fin. In contrast, our gross anatomical observations revealed two distinct retractor analis components in goldfish (ret.ana.d/v in Fig. 3B-D). One occupied a more dorsolateral position and the other a more ventromedial position. For descriptive purposes, we refer to these components here as the retractor analis dorsolateralis and retractor analis ventromedialis, respectively.

In summary, comparison of the gross anatomy of the zebrafish and goldfish anal fins (Figs. 2, 3) revealed clear differences in their serial organization. In zebrafish, the erector, depressor, and inclinator muscles formed repeated units with similar erector-depressor-inclinator arrangements along the anteroposterior axis, with a single retractor analis in the posterior region (Siomava and Diogo 2018) (Fig. 2). In goldfish, the same basic erector-depressor-inclinator components could be recognized, but their organization varied regionally. Anteriorly, no distinct inclinator was evident in the first two radial units, whereas a prominent inclinator became recognizable from approximately the third radial posteriorly (Fig. 3). The same arrangement was observed consistently in all four goldfish specimens examined (Figs. 3 and S2; Table S1). Posteriorly, two retractor analis components were distinguished rather than the single component described in zebrafish. Thus, gross anatomical comparison indicated that the goldfish anal fin shows greater regional differentiation along its anteroposterior axis than the repeated arrangement of similar muscle units observed in zebrafish.

Comparison of the gross anatomy revealed several differences between zebrafish and goldfish, but it also highlighted the technical limitations of gross dissection for more detailed comparison. Although the larger body size of goldfish facilitated dissection (Fig. 1), precise documentation of individual muscle boundaries remained difficult. As in zebrafish, the muscles and associated skeletal elements showed relatively low contrast, and adjacent muscle components could not always be clearly separated in gross-anatomical preparations (Siomava and Diogo 2018) (Fig. 2). This problem was particularly relevant to the inclinator, which was closely associated with the skin and could be damaged or removed during dissection, as also noted in a previous anatomical study of goldfish (Kuznetsov 2007). Gross dissection therefore provided a useful overview of the overall arrangement and regional differences of the anal-fin musculature, but was less suitable for resolving the detailed boundaries and continuity of adjacent muscle components. We therefore next examined the internal organization of these muscles using serial histological sections (Figs. 4-8, S3-S6).

**Figure 4.**
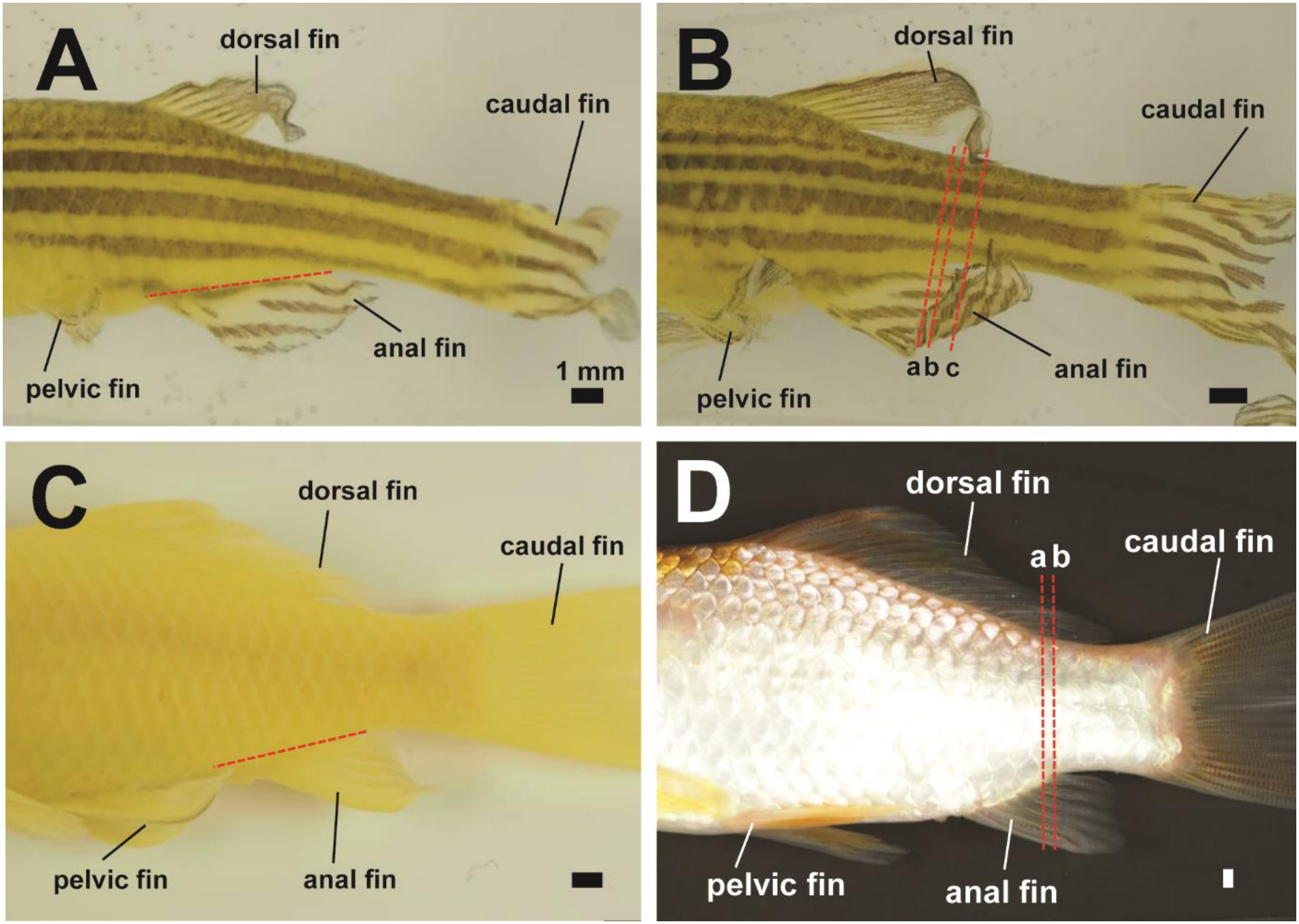
Sectioning planes for histological examination of zebrafish and goldfish anal fins. A, B: Postcranial regions of two Bouin-fixed zebrafish (Danio rerio) used for horizontal (A) and transverse (B) sections. C, D: Postcranial regions of two goldfish (Carassius auratus) used for horizontal (C) and transverse (D) sections. The specimen in C was fixed in Bouin’s solution, whereas the specimen in D was photographed alive. In B, the relatively long anal fin was bent laterally toward the camera during fixation, making it appear closer to the caudal fin than in its normal anatomical position. Red dashed lines indicate the approximate levels and orientations of the histological sections. The sectioning planes indicated in A and C correspond to the horizontal sections shown in Figs. 5 and 7, respectively. The three sectioning levels indicated in B correspond to the transverse sections shown in Fig. 6A-C, and the two levels indicated in D correspond to those shown in Fig. 8A and B.

### Histological organization of the anal-fin musculature

Gross anatomical comparison revealed regional differences in the organization of the anal-fin musculature, particularly in goldfish, but also showed the limitations of dissection for resolving the boundaries and continuity of adjacent muscle components (Figs. 2 and 3). This was especially relevant to the inclinator, which could be partially removed with the skin and was difficult to distinguish consistently from the underlying musculature. In addition, the conspicuously enlarged second radial in goldfish approximately coincided with the region in which the superficial muscle organization changed, suggesting that the relationships among the skeletal and muscular components should be examined more closely across the anteroposterior axis. We therefore examined the anal-fin musculature using serial sections in both horizontal and transverse planes (Figs. 5-8, S3-S6). The approximate levels and orientations of the histological sections are indicated in Fig. 4. All sections were analyzed by F59 immunohistochemistry, to obtain the available information to reveal the connectivity of muscle elements by using the same approach as our previous report (Ota et al., 2025). These complementary orientations allowed the positions and continuity of superficial and deeper muscle components to be traced with respect to the skin, connective tissue, radials, and associated tendinous structures (Figs. 5-8, S3-S6).

**Figure 5.**
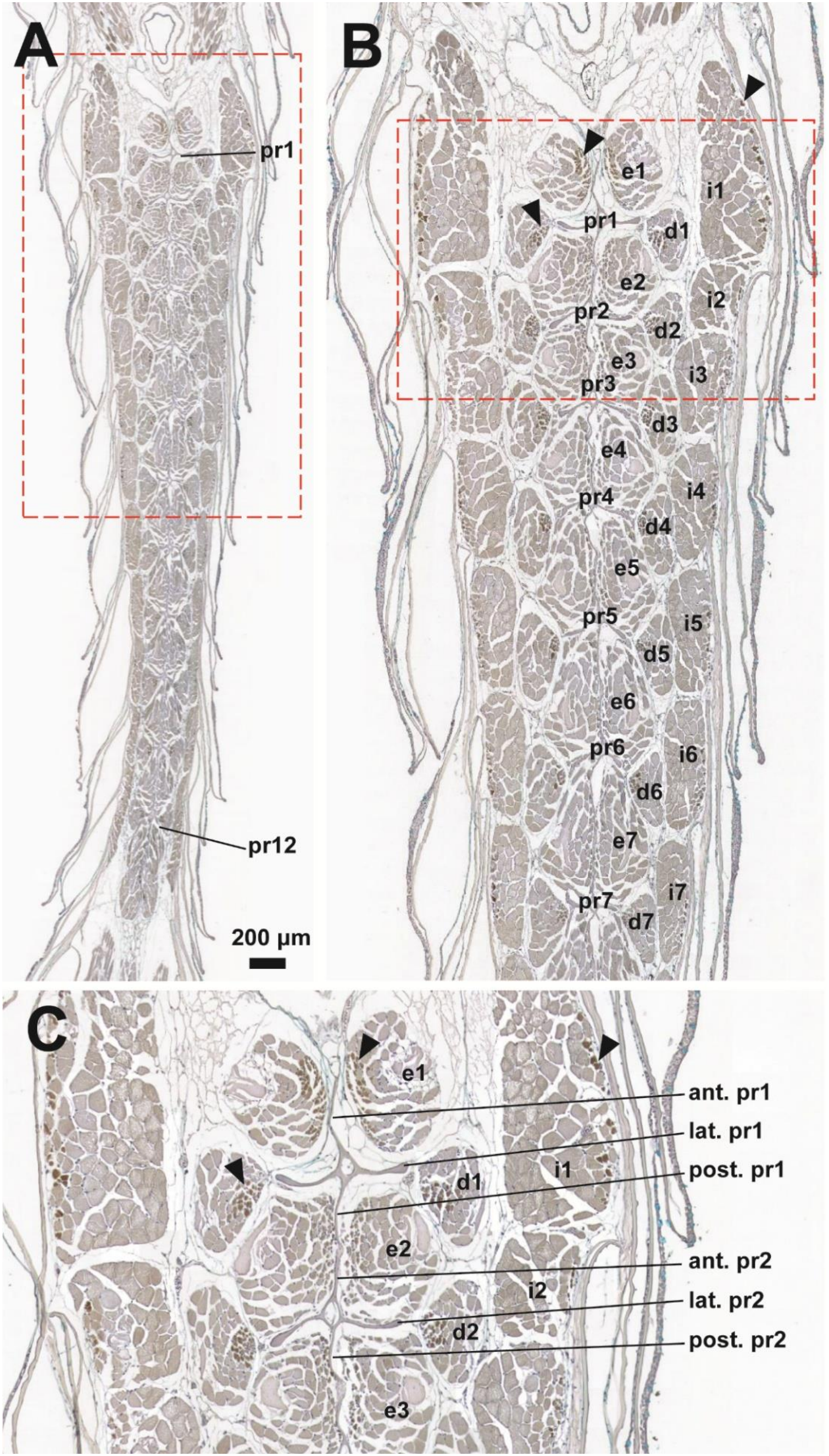
Horizontal sections of the zebrafish anal-fin musculature. A: Overview of the horizontal section showing the arrangement of the anal-fin musculature. B: Magnified view of the region outlined by the red dashed box in A, showing the erector, depressor, and inclinator muscles associated with proximal radials 1-7. C: Further magnified view of the region outlined by the red dashed box in B, showing the anterior, posterior, and lateral sides of the proximal radial. Arrowheads indicate F59-positive muscle fibers. Abbreviations: e, erector muscle; d, depressor muscle; i, inclinator muscle; pr, proximal radial; ant.pr, anterior side of the proximal radial; post.pr, posterior side of the proximal radial; lat.pr, lateral side of the proximal radial. The section shown in A, with magnified views in B and C, corresponds to section 35-5 in Supplementary Fig. S3.

To establish a histological reference for the anteroposterior organization of the anal fin, we first examined slightly oblique horizontal sections of zebrafish, with the sectioning plane aligned with the anatomical orientation of the anal-fin rays and supporting skeletal elements (Figs. 5 and S3). This plane was particularly useful because multiple radials and their associated muscles could be observed in a single histological section. Transverse sections were then examined to resolve relationships that could not be adequately assessed in the horizontal plane (Figs. 6 and S4). The same combination of horizontal and transverse sections was subsequently used in goldfish so that the internal organization of the two species could be compared using equivalent section orientations (Figs. 5-8, S3-S6).

**Figure 6.**
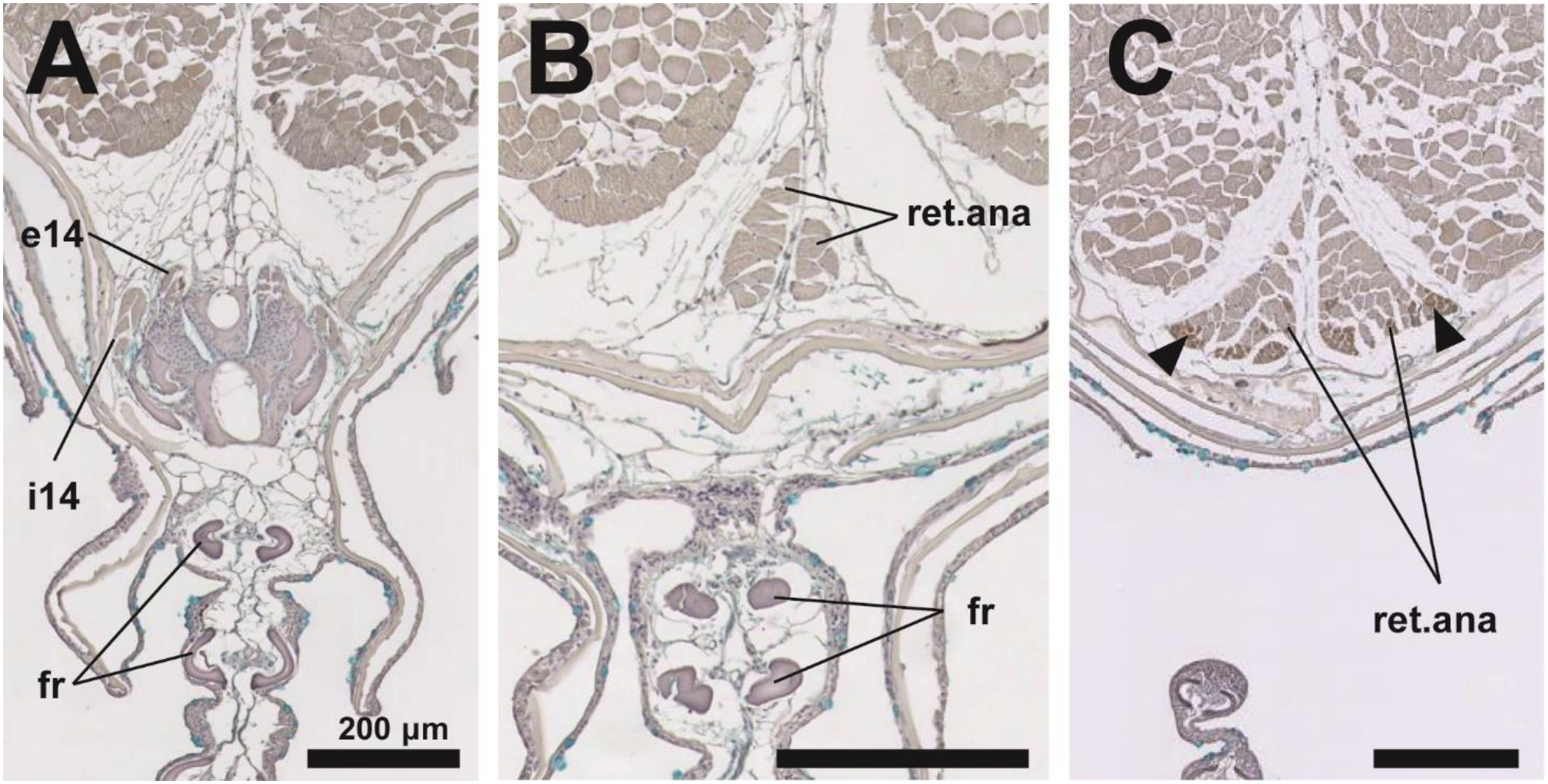
**Transverse sections of the zebrafish anal-fin musculature**. A: Anterior section showing the fourteenth erector and inclinator muscles. B: Section at a more posterior level showing the retractor analis. C: Further posterior section near the junction of the anal fin and trunk, showing the retractor analis with prominent F59-positive muscle fibers. Arrowheads indicate F59-positive muscle fibers. The sections shown in A, B, and C correspond to sections 37-4, 32-8, and 1-8 in Supplementary Fig. S4, respectively.

### Histological organization of the zebrafish anal fin

Horizontal sections of the zebrafish anal fin were obtained at the level of the proximal radials, allowing the internal organization of the fin to be followed continuously along the anteroposterior axis (Fig. 5). In this plane, the first through twelfth proximal radials could be recognized within a single series (Fig 5A). Because the section level passed through the inclinator muscles, the histological arrangement could be related directly to the serial organization observed by gross dissection (Fig. 2). Each proximal radial was sectioned approximately transversely and showed a roughly cruciform profile (Fig. 5B, C). For descriptive purposes, the anterior, posterior, and bilateral sides of the proximal radial were distinguished according to their positions; these regions are indicated as ant.pr, post.pr, and lat.pr on the first proximal radial in Fig. 5C.

At the anterior end of the series, the first erector was located anterior to the first proximal radial, whereas the first depressor was positioned along its lateral side (e1 and d1 in Fig. 5B, C). The inclinator was situated superficial to the depressor, between the deeper musculature and the skin, and was not directly associated with the proximal radial at this section level (i1 in Fig. 5B, C). The second erector occupied the space between the first and second proximal radials, extending from the posterior side of the first proximal radial toward the anterior side of the second (e2 in Fig. 5B, C). The same basic relationship was repeated along the anteroposterior axis, allowing the erector, depressor, and inclinator associated with successive radial units to be distinguished through the twelfth muscle unit level (Figs. 5 and S3). This repeated organization could be recognized on both the dorsal and ventral sides of the fin (Fig. S3).

To further examine muscle organization at levels not fully resolved in the horizontal sections, particularly the posterior-most region of the anal fin, we also examined transverse sections (Figs. 6 and S4). In the anterior section, the fourteenth erector and inclinator muscles were recognizable, whereas the retractor analis was not observed (Fig. 6A). At a more posterior level, bilateral muscle bundles corresponding to the retractor analis became recognizable (Fig. 6B). In the most posterior section, near the level at which the anal fin joins the trunk region, the retractor analis was clearly visible, with prominent F59-positive muscle fibers (Fig. 6C).

F59-positive fibers were detected in the erector and depressor throughout these repeated units (arrowheads in Fig. 5B, C). F59-positive fibers were also present in the inclinator, particularly along its superficial, skin-associated portion. Thus, the horizontal sections showed a series of units with similar erector-depressor-inclinator arrangements along the zebrafish anal fin and provided a histological reference for subsequent comparison with goldfish (Fig. 4).

### Histological organization of the goldfish anal fin

We next examined the goldfish anal fin histologically to determine how the differences observed by gross dissection were represented internally (Fig. 7, and S5). Horizontal sections again allowed the serial arrangement of the proximal radials and associated muscles to be followed along the anteroposterior axis (Fig. 7). As observed by gross dissection, the second proximal radial was conspicuously larger than the remaining radials and provided a clear landmark for identifying the anterior region of the fin (pr2 in Fig. 7). Its lateral side of second proximal radial provided the positional reference for the second radial boundary defined above. The approximate level of the horizontal section is indicated by the black asterisk in Fig. 3B to facilitate comparison with the gross anatomical observations.

**Figure 7.**
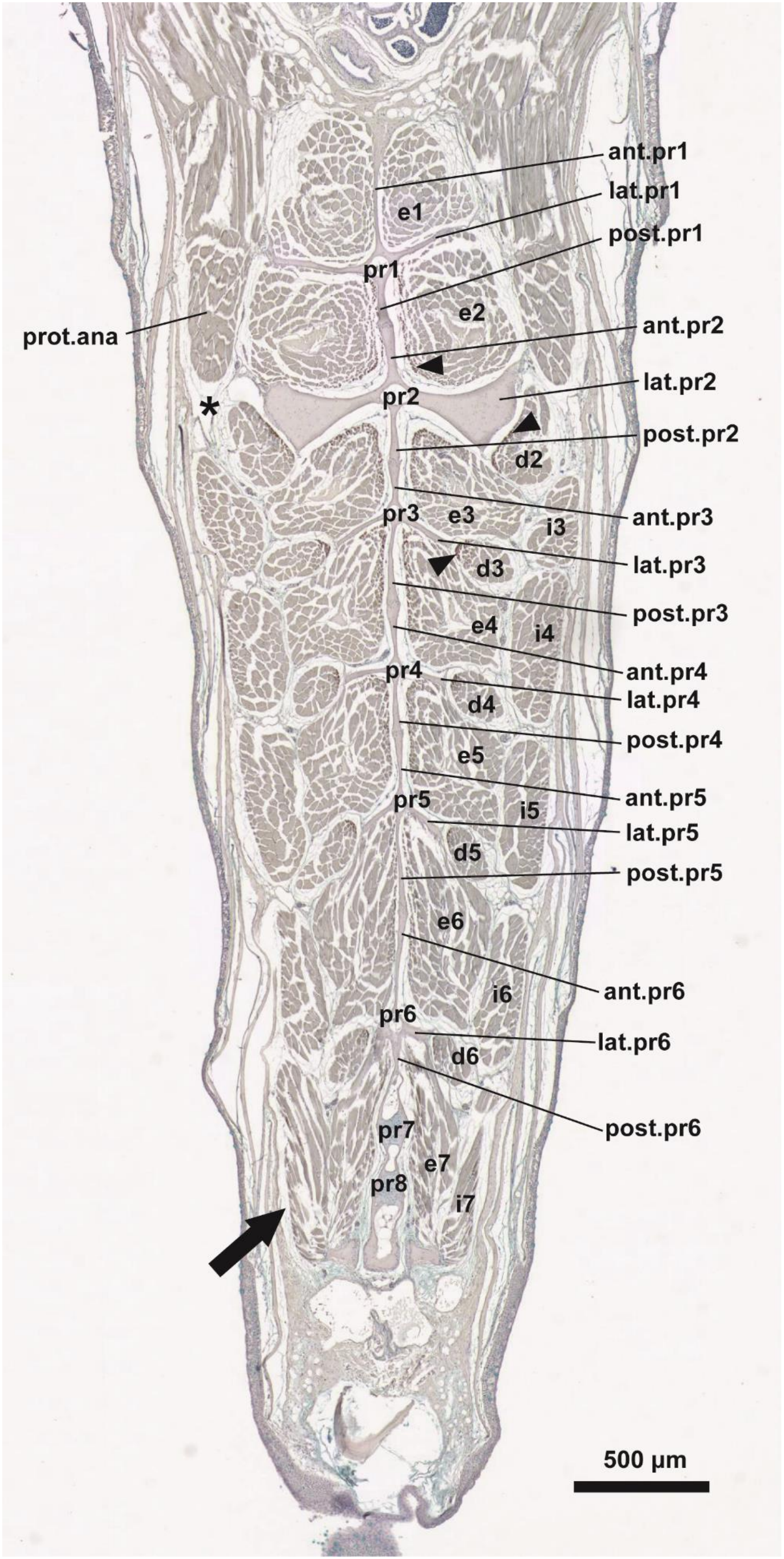
Horizontal section of the goldfish anal-fin musculature. Horizontal section showing the arrangement of the anal-fin muscles and proximal radials. The identified structures are labeled mainly on the right side of the section, except for the protractor analis. Proximal radials 1-8, erector muscles 1-7, depressor muscles 2-6, and inclinator muscles 3-7 are indicated. Black arrowheads indicate representative F59-positive muscle fibers. The black arrow indicates the region where the seventh erector and inclinator muscles appear to be connected. The black asterisk indicates a space lateral to the proximal radial, corresponding to the region marked by the black asterisk in Fig. 3B. The section shown here corresponds to section 64 in Supplementary Fig. S5.

**Figure 8.**
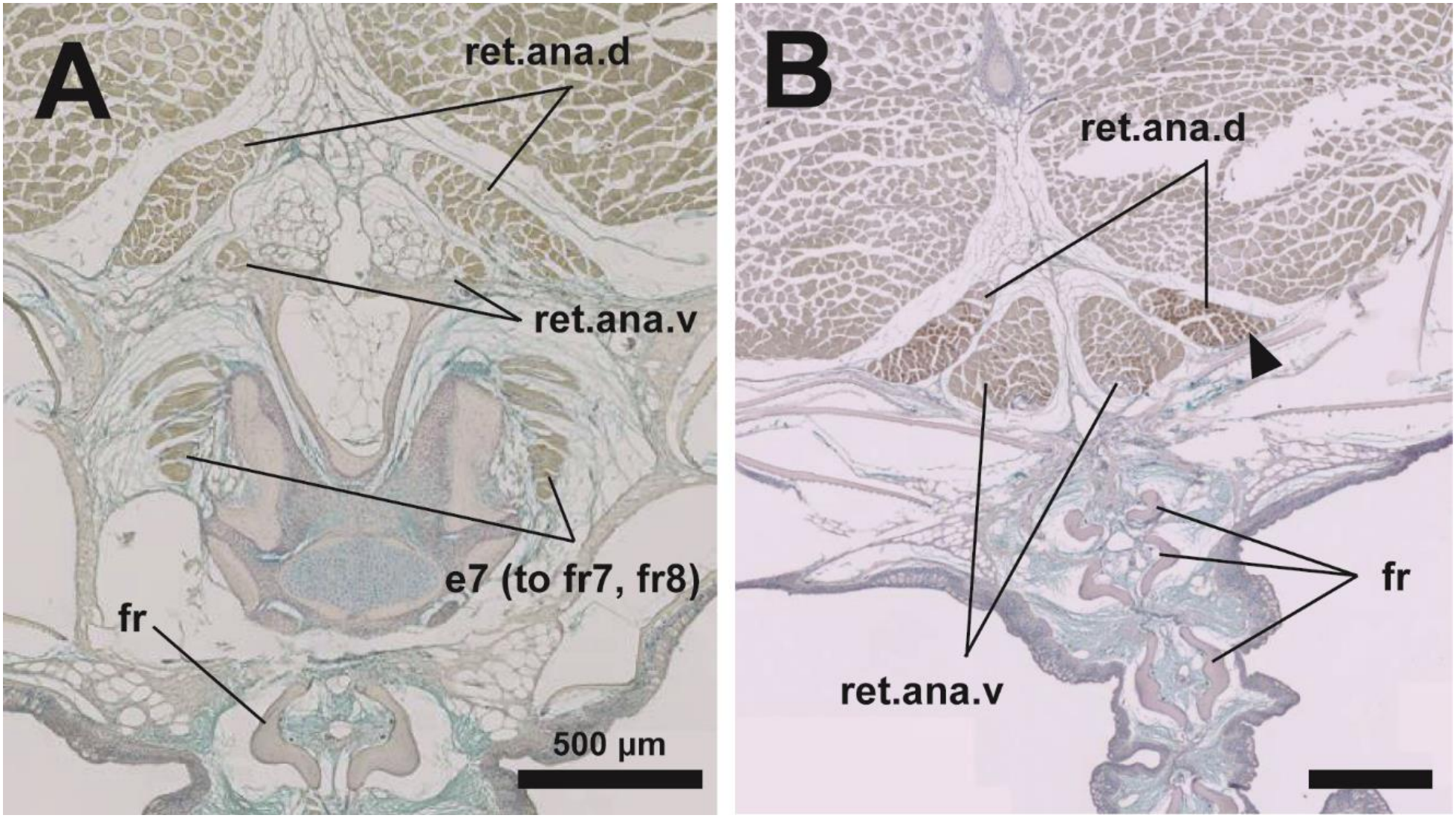
Transverse sections of the goldfish anal-fin musculature. Transverse sections at anterior (A) and posterior (B) levels of the anal-fin region, showing the retractor analis ventromedialis, retractor analis dorsolateralis, seventh erector muscle, and fin rays. Black arrowheads in B indicate representative F59-positive muscle fibers. The sections shown in A and B correspond to panels 13 and 1 in Supplementary Fig. S6, respectively.

The erector muscles could be identified consistently in relation to the proximal radials. The first erector was located anterior to the first proximal radial, the second erector anterior to the second proximal radial, and the more posterior erectors showed the same general serial relationship (pr1, e1 and e2 in Fig. 7 and S5). The second depressor was clearly recognizable along the lateral side of the second proximal radial. Comparison of d2 with d3-d6 revealed a marked difference in their relationship to the inclinator. In d3-d6, the corresponding inclinator occupied the anterolateral side of the depressor, whereas no comparable inclinator was present adjacent to d2. Instead, a region not contacted by any adjacent muscle was present along the anterolateral side of d2 and is indicated by a black asterisk in Fig. 7 (see also Fig 3B). Moreover, toward the posterior-most radial levels, however, the boundaries of the erector and inclinator became less distinct (e7 and i7 indicated by the black arrow in Fig. 7).

The inclinator showed a particularly clear regional difference. No distinct inclinator could be identified around the first and second radial units; the most lateral side at the levels of the first and second radials are occupied by protoractor analis (prot.ana in Fig. 7). In contrast, a recognizable inclinator was present from approximately the third radial posteriorly (i3-i7 in Fig. 7). Around the middle portion of the fin, particularly at approximately the third to sixth radial units, the erector, depressor, and inclinator could all be distinguished relatively clearly (see Figs. 3B-D and 7). Thus, the horizontal sections confirmed the anteroposterior differences suggested by the gross anatomical observations rather than revealing a uniform repetition of equivalent muscle units throughout the fin.

The protractor analis was also recognizable in the anterior region of the horizontal sections (prot.ana in Fig. 7). At this level, it was spatially separated from the more posterior superficial inclinator musculature and lay superficial or lateral to the anterior erector muscles (e1 and e2 in Fig. 7). A conspicuous interval was present between the protractor analis and the third inclinator, exposing the underlying depressor musculature (d2 and the black asterisk in Fig. 7). This relationship was also observed in adjacent horizontal sections, indicating that the separation was not restricted to a single section level (Fig. S5). Examination of successive dorsoventral levels further clarified the course of the protractor analis and its relationship to the surrounding skeletal and muscular structures.

The posterior region was examined further in transverse sections, particularly to evaluate the retractor analis musculature (Fig. 8). Four muscle bundles were recognized, corresponding to two bilateral pairs (ret.ana.d/v in Fig. 8). One pair occupied a more dorsolateral position and the other a more ventromedial position, consistent with the two retractor analis components identified by gross dissection (Fig. 3).

Both contained F59-positive fibers, although the signal was more prominent in the dorsolateral component (the arrowhead in Fig. 8). The two pairs also differed in their anteroposterior extent. The ventromedial retractor analis was almost unrecognizable by the level of the posterior-most radial, whereas the dorsolateral retractor analis remained visible at this level and extended farther anteriorly (Fig. 8). The transverse sections therefore supported the distinction between the two retractor analis components observed during gross dissection (Fig. 3).

F59 immunohistochemistry provided additional information on the organization of these muscle components. In zebrafish, F59-positive fibers were present in the erector, depressor, and inclinator, with prominent positive fibers concentrated laterally in the inclinator, toward the skin (Fig. 5B, C). In goldfish, clearly recognizable F59-positive fibers were also present in the erector and depressor (Fig. 7). In contrast, the inclinator in the anterior-to-middle portion of its identifiable series did not show a comparable lateral concentration of F59-positive fibers (i3-i7 in Fig. 7). Because the zebrafish and goldfish sections were processed on different slides, absolute staining intensity was not compared directly between species (Materials and Methods). Within individual goldfish sections, however, the clear F59 signal in the erector and depressor provided an internal reference for the less distinct labeling observed in the adjacent inclinator (Fig. 7).

Overall, the histological observations confirmed that the principal muscle components identified in zebrafish were also recognizable in goldfish, but their arrangement was not uniform along the fin (Fig. 9). The middle region showed the clearest erector-depressor-inclinator organization. Anteriorly, no distinct inclinator was recognizable around the first and second radial units, whereas posteriorly the boundaries among adjacent muscle components became less distinct. Together with the presence of two distinct retractor analis components with different anterior extents, these observations demonstrated clear regional differences in the internal organization of the goldfish anal-fin musculature.

**Figure 9.**
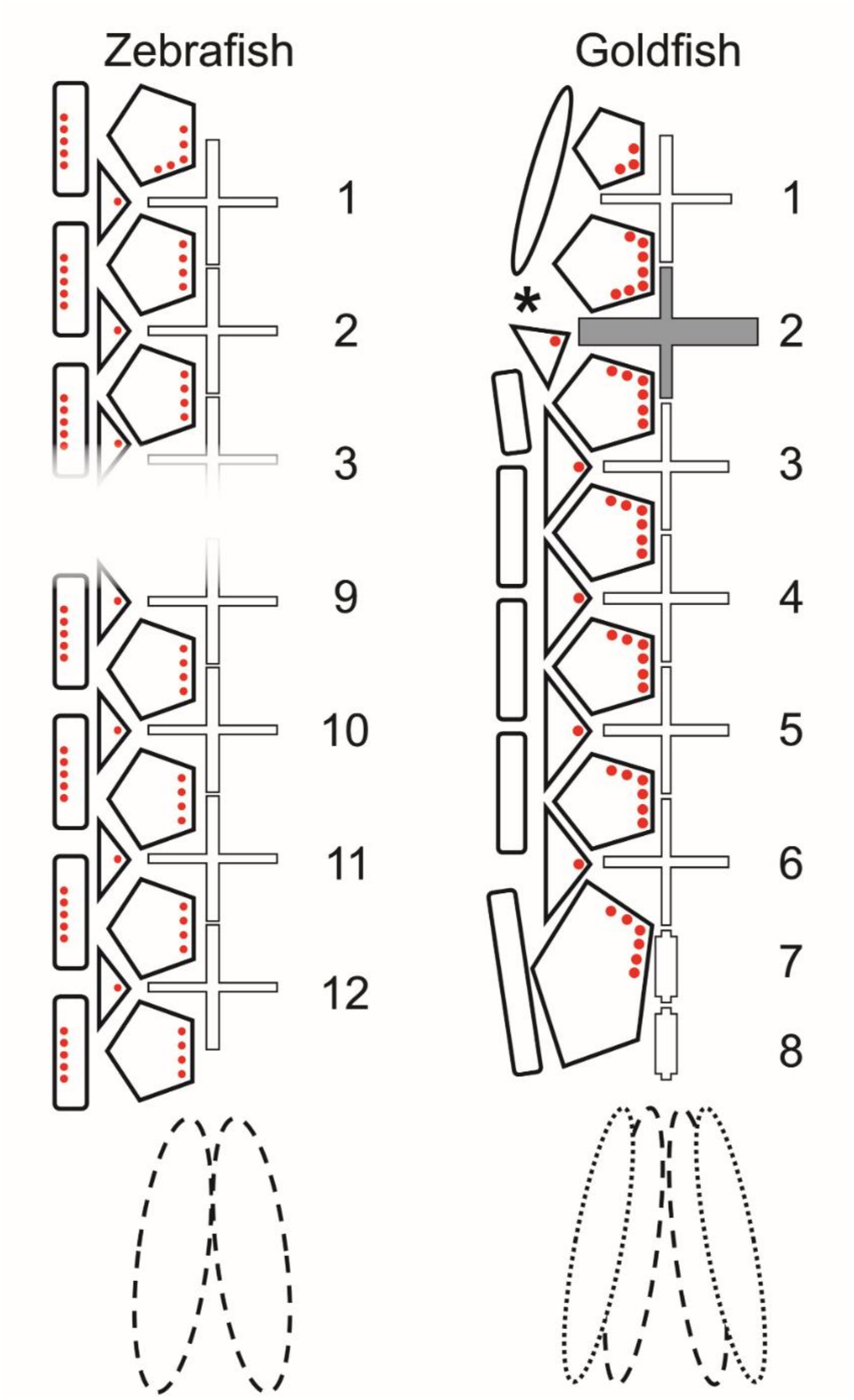
Schematic representations of transverse sections through the anal fins of zebrafish and goldfish. The illustrations show the relative positions and organization of the anal-fin musculature at different radial levels in the two species. Inclinator, depressor, and erector muscles are represented by rectangles, triangles, and pentagons, respectively. The supporting radials are depicted as cross-shaped structures, with the enlarged second radial of goldfish highlighted in gray. The retractor analis muscles are represented by ovals outlined with dashed or dotted lines. Red dots indicate the distribution of red muscle fibers within the three anal-fin muscles (erector, depressor, and inclinator). Red muscle fibers are also present in the retractor analis, but their distribution is omitted from the illustrations. The black asterisk indicates a space lateral to the proximal radial. Numbers indicate the corresponding radial levels along the anteroposterior axis of the anal fin.

## DISCUSSION

Our comparison of the anal-fin musculature of zebrafish and goldfish revealed a shared basic organization comprising erector, depressor, and inclinator muscles, but marked differences in their arrangement along the anteroposterior axis. In zebrafish, these components formed repeated units with similar erector-depressor-inclinator arrangements along the fin, whereas in goldfish their arrangement varied substantially by region (Figs. 2, 3, 5-8). Anteriorly, no distinct inclinator was recognizable around the first and second radial units, and the typical erector-depressor-inclinator arrangement became apparent from approximately the third radial posteriorly. This anterior transition is described in relation to the second radial boundary defined (Figs. 3B and 7). At the posterior-most levels, around the seventh and eighth radials, the boundaries among the three muscle components became progressively less distinct. Goldfish also possessed two recognizable retractor analis components, in contrast to the single component described in zebrafish (Siomava and Diogo 2018; Figs. 3, 6, 8). Thus, the goldfish anal fin exhibits pronounced regional differentiation within a shared muscular framework rather than a uniform repetition of equivalent muscle units (Fig. 9).

These findings are broadly consistent with earlier anatomical accounts of goldfish. Storch’s (1911) description appears to have recognized inclinators associated with more posterior units, while leaving their anterior organization incompletely resolved (Storch 1911). Kuznetsov (2007) likewise identified inclinators and noted that their close association with the skin made them susceptible to damage during skin removal (Kuznetsov 2007). These earlier observations therefore appear to have captured aspects of the nonuniform organization documented here. By combining gross dissection with serial histological sections, we were able to establish the positional relationships among the superficial muscles, deeper muscles, and supporting skeleton more clearly (Figs. 2, 3, 5, 7). Our observations extend these earlier descriptions through histological examination and provide a firmer anatomical basis for discussing the evolution of the goldfish anal-fin musculature.

The differences observed in goldfish thus extend beyond external fin morphology to include localized reorganization of muscle positions, boundaries, and continuity. Both species possess the principal erector, depressor, and inclinator components, but goldfish differ in their regional arrangement and relationships, including the lack of a distinguishable inclinator in the anterior units (Fig. 7 and 9). This finding addresses the question raised in the aforementioned part: how do muscle organization and histological features vary with external anal-fin morphology, and which features remain shared between related fishes? Morphological and functional specialization of the fin may have contributed to these regional differences. We therefore consider the anterior specialization associated with the second radial boundary, followed by the changes in muscle boundaries and retractor analis organization in the posterior region. Regional differences in fin-ray morphology, muscle mass, mobility, and flexibility have also been documented in the dorsal and anal fins of bluegill sunfish, providing a comparative example of positional variation within a fin (Chadwell and Ashley-Ross 2012). That study links regional musculoskeletal differences to possible functional differences, without establishing the function of the goldfish modifications described here.

The conspicuously stout ray 2 and its enlarged second proximal radial are the most prominent skeletal features associated with the second radial boundary (Figs. 1D, 3, 7). Their position approximately coincides with the transition from the atypical anterior muscle arrangement to the more clearly differentiated erector-depressor-inclinator organization farther posteriorly (Figs. 3, 7, S5). The specialization of ray 2 and its supporting skeleton may therefore be associated with regional modification of the surrounding musculature.

To explore the evolutionary significance of this correspondence, we consider both functional and developmental perspectives. Functionally, ray 2 is stouter and more robust than the posterior fin rays, and its supporting radials, particularly the second proximal radial, are also strongly developed. Erecting and supporting this robust ray could increase the dorsoventral extent of the fish, including its anal fin, and thereby contribute to defense against predators. Although we did not directly test the defensive function or selective significance of ray 2, previous studies provide a basis for considering this possibility. Greater prey body depth can prolong handling time, and predators may preferentially consume shallower-bodied prey (Nilsson et al. 1995; Nilsson and Brönmark 2000). A phylogenetic comparison of teleosts also found an association between dorsal and anal fin spines and increased body depth, supporting the interpretation that body shape and fin spines can act synergistically in defense (Price et al. 2015). These findings suggest that deploying the robust ray 2 when needed could similarly make ingestion more difficult.

The relationship between body depth, fin development, and defense is nevertheless influenced by several factors. In European crucian carp, *Carassius carassius*, body depth can increase in the presence of predators (Brönmark and Miner 1992), but deeper bodies also develop under conditions of low population density and abundant food without piscivores, and changes in body shape are associated with growth (Holopainen et al. 1997; Vøllestad et al. 2004). Predator exposure in *C. carassius* can also induce larger fins and increased dorsal-fin display area, linking changes in fin morphology with deployment behavior (Hulthén et al. 2024). These studies do not establish that the enlargement of ray 2 in goldfish is an adaptation to predation. If, however, ray 2 contributes to defense by increasing the dorsoventral extent of the deployed fin, its musculature may place greater emphasis on erecting and supporting a robust ray than on finely adjusting a flexible ray laterally. Such a difference in functional demands is consistent with the absence of a clearly distinguishable superficial inclinator around ray 2 (Figs. 3 and 7) and suggests that the atypical anterior muscle arrangement may reflect specialization for erection and support.

The muscular differences across the second radial boundary can also be considered developmentally. Posterior to this boundary, particularly in the middle region, the goldfish musculature resembles the erector-depressor-inclinator arrangement of zebrafish. Descriptions of zebrafish fin-muscle development therefore provide a comparative starting point: the anal-fin musculature differentiates into superficial and deep components, with the inclinator overlying the deeper erector and depressor muscles (Siomava et al. 2018).

Nevertheless, comparison with the largely repeated zebrafish organization alone does not explain the anterior specialization in goldfish. Hox-dependent differences in the positioning and extent of dorsal and anal fins in zebrafish and medaka provide a broader developmental context for regional skeletal organization (Adachi et al. 2024). This concerns the formation of fin territories along the body axis, rather than the muscle boundary identified here or the identity of individual fin rays. Relevant insights come from the development of spine-like fin rays in zebrafish carrying combined *hox13* mutations (Corcoran et al. 2026) and from the mechanisms separating spiny and soft-rayed domains in cichlid median fins (Höch et al. 2021). In the latter study, the domain boundary was marked by mutually exclusive expression of *hoxa13a/b* and *alx4a/b*-*tbx2b*, while manipulation of BMP signaling, including disruption of *gremlin1b*, induced transformations between spines and soft rays. These studies primarily concern skeletal differentiation, and given the differences in species and fin organization, it remains uncertain whether the same mechanisms are involved in the formation of the boundary associated with the second radial in goldfish. However, these findings may provide clues to the molecular mechanisms underlying this boundary and how different muscle morphologies arise anterior and posterior to it.

Combining this developmental interpretation with the functional considerations above suggests that anterior specialization in the goldfish anal fin may reflect an interaction between regional musculoskeletal development and the demands of erecting and supporting ray 2. Regional differentiation during development could produce the stout ray, enlarged second proximal radial, and muscle arrangement that differs from the repeated muscle units in the middle region, together forming a structure suited to deployment and support. If this structure contributes to defense, predator-mediated selection may have favored its elaboration or maintenance. These possibilities remain to be tested, as the present study did not directly examine the developmental processes underlying these structures or the locomotor and defensive functions of ray 2.

Despite these uncertainties, the distinctive features of this ray and its associated musculoskeletal system provide a basis for considering how natural selection acting on ancestors of the goldfish lineage may have contributed to the specialization of the muscles and skeletal elements anterior to the second radial boundary. Furthermore, a recent study using genetically modified zebrafish demonstrated that changes in motor innervation can induce some slow and intermediate muscle fibers to acquire fast-muscle characteristics (Zempo et al. 2020). This finding raises the possibility that the differences in muscle fiber distribution observed in the present study may also reflect histological plasticity associated with neural innervation or locomotor activity. Future comparative investigations of musculoskeletal development and motor innervation in the anal fins of goldfish and zebrafish may provide insights into how these specialized skeletal and muscular structures, as well as differences in muscle fiber distribution, arise during development and have evolved in these lineages.

In contrast to the anterior region, the posterior region is more difficult to interpret functionally. Anteriorly, the stout ray 2 and enlarged second proximal radial provide conspicuous skeletal specializations that can be related to the change in muscle arrangement. The posterior region lacks a comparable enlargement of an individual ray or supporting skeletal element, yet the boundaries among erector, depressor, and inclinator muscles become less distinct toward the posterior end, and two retractor analis components are recognizable (Figs. 3, 7, 8). Posterior regional modification is therefore evident, but its functional significance is difficult to infer from skeletal morphology alone.

To place these regional anatomical differences in a broader context, we next consider the distribution of F59-positive fibers in zebrafish and goldfish. F59 immunohistochemistry revealed a clear interspecific difference in the relative distribution of positive fibers, particularly within the inclinator. In zebrafish, F59-positive fibers occurred in the erector and depressor as well as the inclinator, where prominent positive fibers were concentrated laterally toward the skin (Fig. 5). In goldfish, the erector and depressor also contained clearly recognizable F59-positive fibers, whereas the anterior-to-middle portion of the identifiable inclinator series lacked a comparable lateral concentration of positive fibers (Fig. 7). The observations, supported by differences in F59 staining intensity assessed using internal references within individual sections, therefore indicate a difference between zebrafish and goldfish in the relative spatial distribution of F59-positive fibers within the anal-fin musculature (Figs. 5 and 7).

This histological difference suggests that the functional contribution of the inclinator may differ between the two species. F59 immunostaining revealed prominent slow muscle fibers laterally in the zebrafish inclinator, whereas a comparable distribution was not evident in the goldfish inclinator. Because slow muscle is suited to sustained and repeated contraction, this distribution is consistent with a contribution of the zebrafish inclinator to sustained lateral adjustment of individual fin rays (Altringham and Ellerby 1999). In goldfish, a comparable lateral concentration of positive fibers was not clearly recognizable, and no independent inclinator was evident in the first two radial units. Electromyographic studies of the bluegill dorsal fin show that inclinator activity varies with locomotor behavior and contributes to control of fin stiffness and posture (Jayne et al. 1996). Although this evidence concerns the dorsal fin of another species, it provides a functional comparison for interpreting inclinator organization. Fine and sustained control of individual fin-ray units may consequently be less prominent in the goldfish anal fin than in zebrafish. F59 staining alone cannot determine the full fiber-type composition or contractile properties of these muscles. Nevertheless, the observed differences in F59-positive fiber distribution may provide clues to their functional differences.

Under this interpretation, the seemingly different anterior and posterior modifications can be viewed as parts of a broader change in anal-fin control. Anteriorly, the robust ray 2 and its supporting skeleton are well developed, while a typical inclinator is not recognizable around them. In the middle region, the inclinator is anatomically distinct but lacks a comparable lateral concentration of F59-positive fibers. Posteriorly, the boundaries among the erector, depressor, and inclinator become less distinct, and rays 7 and 8 share the posterior-most radial (Figs. 3 and 7). Together, these features are consistent with a greater emphasis on support associated with the robust anterior ray and movement of the fin as a coordinated structure, with less emphasis on fine, independent control of each ray. Comparing fin kinematics, individual muscle activity, and innervation in conjunction with these histological observations could connect the regional modifications described here to actual fin movements and clarify the units through which the goldfish anal fin is controlled.

Our study focused on the anal fin and did not directly compare dorsal-fin musculature. Such a comparison would be particularly informative for interpreting the functional differences between goldfish and zebrafish. Their relative dorsal- and anal-fin proportions differ: goldfish have a relatively small anal fin compared with their large dorsal fin, whereas the anal fin is more extensive in zebrafish (Fig. 1). If these differences are accompanied by muscular specialization, the relative development of the inclinator and other muscles, together with the distribution of F59-positive fibers, may also differ between fins and species. Goldfish also possess a robust anterior dorsal-fin ray, making its associated inclinator organization and fiber distribution useful comparisons for the anal-fin condition. Functional studies in other teleosts show that dorsal and anal fins can act together while contributing differently to force production and postural control (Standen and Lauder 2005, 2007). Comparing the two fins within individuals and between species could therefore help distinguish fin-specific specialization from changes shared across the goldfish median fins, and reveal how differing functional demands relate to muscle arrangement and fiber distribution.

Comparisons among phylogenetically distant ray-finned fishes and highly specialized taxa have been central to understanding median-fin muscle evolution. Studies including gars and bowfin document the widespread occurrence of erector, depressor, and inclinator components, whereas the contrasting dorsal- and anal-fin organizations of *Polypterus* illustrate that dorsal and ventral median fins can be modified in different ways (Siomava et al. 2020). Comparisons of triggerfishes, porcupinefishes, and ocean sunfishes likewise reveal substantial variation in the form, arrangement, and even presence of particular muscle components, including the inclinator (Raven 1939). These studies establish both a broadly shared anatomical framework and the considerable scope for its evolutionary modification. The developmental studies of cichlids and zebrafish discussed above further show how regional differences in fin-ray identity and morphology can be generated by developmental patterning mechanisms (Höch et al. 2021; Corcoran et al. 2026), providing a basis for relating regional differences in adult anatomy to their formation.

Adding more localized differences in muscle arrangement and fiber distribution between relatively closely related species to these comparative and developmental findings allows median-fin evolution to be examined across a finer range of anatomical variation. In addition to extreme changes in muscle organization or pronounced differentiation between spines and soft rays, comparisons can address how far muscle positions, boundaries, and fiber distributions vary while the basic erector-depressor-inclinator framework is retained. Such comparisons can reveal how regional specializations arise within a conserved organization and help connect the large anatomical differences observed across distant lineages with experimental analyses of particular developmental mechanisms.

The zebrafish-goldfish comparison provides an example of variation at this intermediate scale. Although both cypriniform fishes share the same principal anal-fin muscle components, goldfish show pronounced anteroposterior regionalization: muscle organization changes around ray 2 and the enlarged second proximal radial, the inclinator exhibits a different relative distribution of F59-positive fibers, and posterior muscle boundaries are less distinct (Fig. 7). This comparison therefore provides material for examining how local skeletal morphology, muscle arrangement, and muscle-fiber distribution can vary together within a shared anatomical framework. Combining comparisons of related species with developmental genetic studies of spiny-rayed fishes and broader comparative anatomy could further clarify how regional specialization evolves while the basic organization of median fins is retained.

## CONCLUSIONS

Zebrafish and goldfish are relatively closely related and widely used model fishes, yet their anal-fin musculature differs despite a shared basic organization. Zebrafish have repeated erector-depressor-inclinator units, whereas goldfish show regional modifications, including the absence of a distinct inclinator around the first two radial units and less distinct muscle boundaries posteriorly. F59 immunostaining also revealed differences in the distribution of positive fibers. These findings suggest that muscle organization and fiber distribution may undergo evolutionary modification while the basic muscular framework is retained. This study demonstrates that comparisons between relatively closely related model fishes can reveal differences in fin-muscle organization and provide a basis for further research on its evolution.

## Abbreviations and Symbols

## Abbreviations

ant.pr: anterior side of the proximal radial
d1-d13: depressor muscles 1-13
e1-e13: erector muscles 1-13
fr1-fr14: fin rays 1-14
i1-i13: inclinator muscles 1-13
lat.pr: lateral side of the proximal radial
post.pr: posterior side of the proximal radial
pr1-pr13: proximal radials 1-13
prot.ana: protractor analis
ret.ana: retractor analis
ret.ana.d: retractor analis dorsolateralis
ret.ana.v: retractor analis ventromedialis

## Symbols used in figures

black arrowhead: F59-positive muscle fibers

black asterisk: region not contacted by an adjacent muscle red dashed

line: approximate level of the histological section

## Acknowledgments

We thank Wen-Hui Su (SHUEN-SHIN Breeding Farm) and You Syu Huang (formerly of the Aquaculture Breeding Institute, Hualian) for technical advice on goldfish breeding in Taiwan. We thank the following current and former members of the Yilan Marine Research Station, Institute of Cellular and Organismic Biology: the late Hung-Tsai Lee, Chia-Chun Lee, Chihi-Chiang Lee, and Tsai-Han Chuan for assistance with aquarium maintenance; Chi-Fu Hung, Jhih-Hao Wei, and Fei Chu Chen for administrative support; and Teng Yu-Feng (Big Wind Technology Co., Ltd.) and Shi-Chieh Liu for assistance with aquarium system design. We thank He Nan Huang (YU SGING Bio-Tech Co., Ltd.) and Pao-Chiang Chou (PURIGO Biotechnology Co., Ltd.) for assistance in sourcing experimental materials and supplies, and F.L. Lu (YuanLi Instrument Co., Ltd.) for technical support for image acquisition. We also acknowledge the Taiwan Zebrafish Core Facility at Academia Sinica.

## Authors’ contributions

Kinya G. Ota conceived and designed the study. Ing-Jia Li performed the dissections and histological analyses. Ing-Jia Li acquired and interpreted the images. Chen-Yi Wang provided specimens and technical resources. Kinya G. Ota and Ing-Jia Li drafted the manuscript, and Kinya G. Ota, Ing-Jia Li, and Gembu Abe reviewed and edited it. All authors read and approved the final manuscript.

## Availability of data and materials

The specimen information and images supporting this study are available in depositar athttps://n2t.net/ark:/37281/k5q3t1h2j

## Consent for publication

Not applicable.

## Ethics approval consent to participate

All experimental procedures involving fish were conducted in accordance with the animal care and use protocol approved by the Institutional Animal Care and Use Committee at Academia Sinica (Protocol ID: 23-10-2073).

## SUPPLEMENTARY TABLES

**Supplementary Table S1.** Specimens examined in the comparative analysis of anal-fin musculature.

| Specimen ID | Standard length (mm) | Method (IHC(orientation)) | Figure |
|---|---|---|---|
| SC-2026-0505-ZF01-0519 | 35.3 | F59 IHC (transverse) | Fig. 4, Fig. 6 |
| SC-2026-0505-ZF02-0831 | 32.5 | F59 IHC (horizontal) | Fig. 4, Fig. 5 |
| GR-ZF01-2024YD-2026-0930 | 37.2 | Gross dissection | Fig. 1, Fig. 2 |
| GR-ZF02-2024YD-2026-0604 | NA | Gross dissection | NA |
| SC-GF01-2026-0422 | 102.7 | F59 IHC (transverse) | Fig. 4, Fig. 8 |
| SC-0506-GF02-0826 | 50.6 | F59 IHC (horizontal) | Fig. 4, Fig. 7 |
| GR-GF01-2024-0329-02-1001 | 120 | Gross dissection | Fig. S2 |
| GR-GF02-2024-0329-02-1014 | 97.3 | Gross dissection | Fig. S2 |
| GR-GF03-2025-YD-1015 | 113 | Gross dissection | Fig. 1 |
| GR-GF04-2025-YD-1016 | 100 | Gross dissection | Fig. 3 |

Note: Specimen IDs contain embedded species codes (GF, goldfish; ZF, zebrafish). IHC, immunohistochemistry. NA, not available.

## SUPPLEMENTARY FIGURE LEGENDS

**Supplementary Figure S1. Skeletal morphology of the single tail common goldfish**(A) Whole-body lateral view of a cleared-and-stained juvenile goldfish. (B) Grayscale image of the specimen shown in A. (C) Magnified view of the anal-fin region of the same specimen, showing the enlarged second proximal radial and its associated fin ray. Source images available at https://n2t.net/ark:/37281/k5q3t1h2j, licensed under CC BY-NC-SA 4.0, © Kinya G. Ota and Ing-Jia Li (2026).

**Supplementary Figure S2. Gross anatomy of the anal-fin musculature in two additional goldfish (*Carassius auratus*).**Lateral views of the third (A, B) and fourth (C-G) goldfish specimens used for gross anatomy. The third specimen: (A) Lateral view of the live fish. (B) Anal-fin region following removal of the skin and part of the hypaxial musculature. The fourth specimen: (C) Lateral view of the live fish. (D-G) Successive stages of dissection of the anal-fin region. (D) After removal of the scales. (E) After removal of the skin. (F) Following ethanol treatment of the preparation shown in E. (G) Following partial separation of the inclinator muscle from the surrounding musculature. Source images available at https://n2t.net/ark:/37281/k5q3t1h2j, licensed under CC BY-NC-SA 4.0, © Kinya G. Ota and Ing-Jia Li (2026).

**Supplementary Figure S3. Serial horizontal sections of the zebrafish anal-fin musculature.** Complete series of horizontal histological sections from the same specimen shown in Fig. 5, illustrating the arrangement of the erector, depressor, and inclinator muscles and their spatial relationships with the proximal radials at successive section levels. Arrowheads indicate F59-positive muscle fibers. The section labeled 35-5 corresponds to the section shown in Fig. 5. Source images available at https://n2t.net/ark:/37281/k5q3t1h2j, licensed under CC BY-NC-SA 4.0, © Kinya G. Ota and Ing-Jia Li (2026).

**Supplementary Figure S4. Serial transverse sections of the zebrafish anal-fin musculature.** Series of selected transverse histological sections from the same specimen shown in Fig. 6, illustrating the arrangement of the anal-fin muscles at successive section levels. Arrowheads indicate F59-positive muscle fibers. The sections labeled 37-4, 32-8, and 1-8 correspond to those shown in Fig. 6A, 6B, and 6C, respectively. Source images available at https://n2t.net/ark:/37281/k5q3t1h2j, licensed under CC BY-NC-SA 4.0, © Kinya G. Ota and Ing-Jia Li (2026).

**Supplementary Figure S5. Serial horizontal sections of the goldfish anal-fin musculature.** Complete series of horizontal histological sections from the same specimen shown in Fig. 7, illustrating the arrangement of the erector, depressor, and inclinator muscles and their spatial relationships with the proximal radials at successive section levels. Arrowheads indicate F59-positive muscle fibers. Section 64 corresponds to the section shown in Fig. 7. Source images available at https://n2t.net/ark:/37281/k5q3t1h2j, licensed under CC BY-NC-SA 4.0, © Kinya G. Ota and Ing-Jia Li (2026).

**Supplementary Figure S6. Serial transverse sections of the goldfish anal-fin musculature.** Complete series of transverse histological sections from the same specimen shown in Fig. 8, illustrating the arrangement of the anal-fin muscles at successive section levels. Arrowheads indicate F59-positive muscle fibers. The sections shown in panels 1 and 13 correspond to those shown in Fig. 8B and 8A, respectively. Source images available at https://n2t.net/ark:/37281/k5q3t1h2j, licensed under CC BY-NC-SA 4.0, © Kinya G. Ota and Ing-Jia Li (2026).

