## Supplementary figures and images for "Comparative anatomy and histology of the anal-fin musculature in zebrafish and goldfish"

### Supplementary_Figure_S1

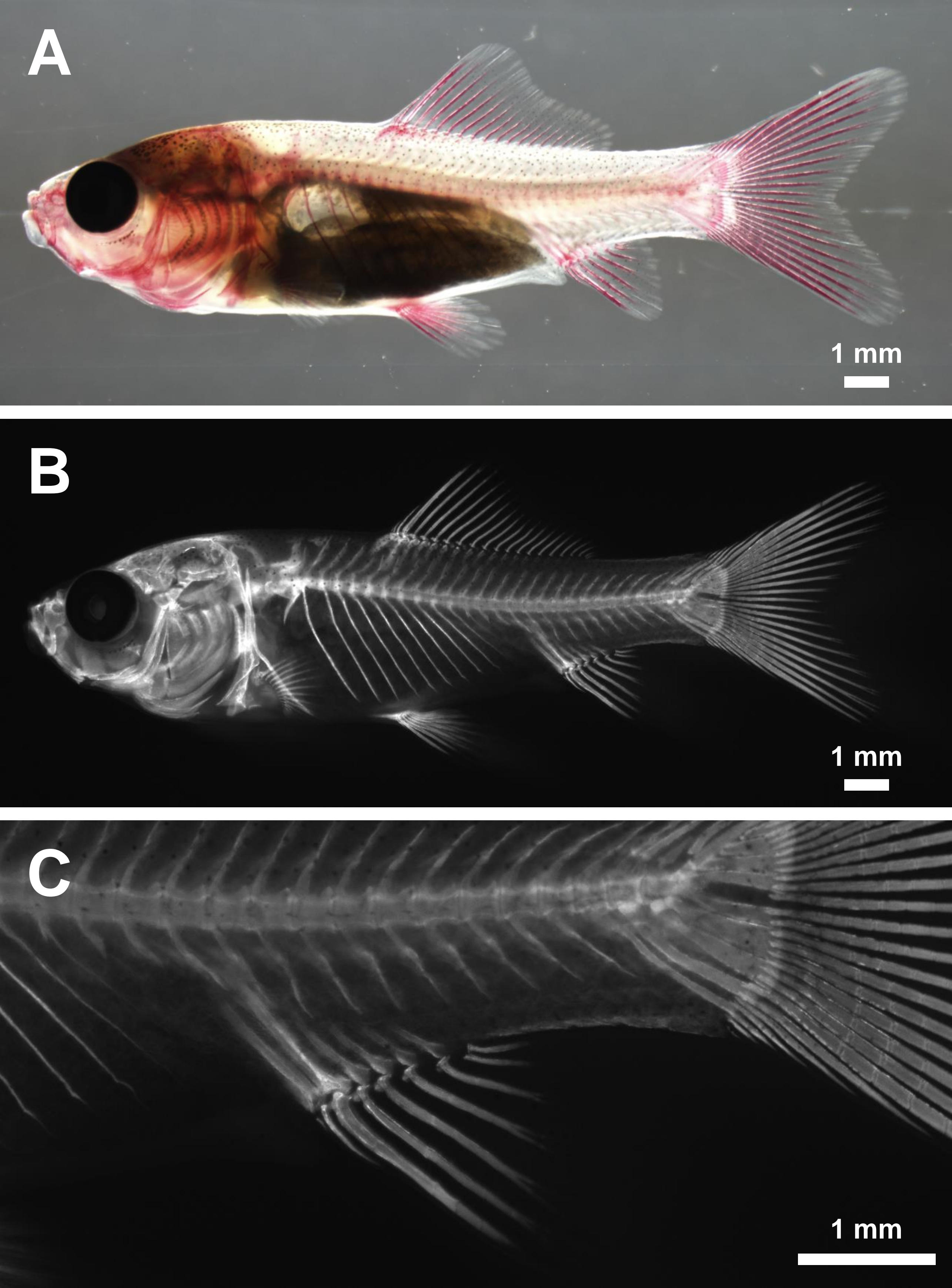


A
1 mm
B
1 mm
C
1 mm

### Supplementary_Figure_S2

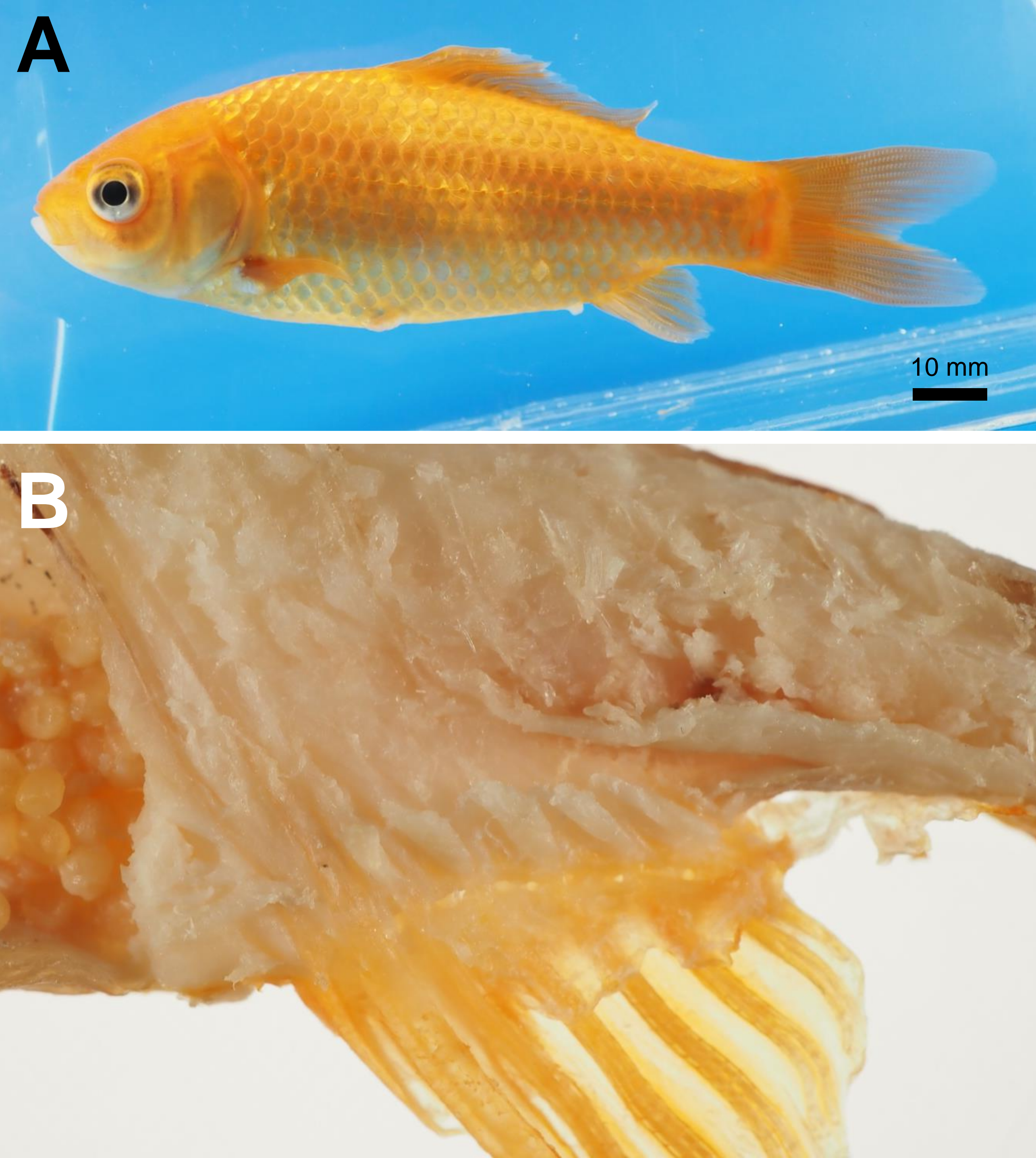

A
10 mm
B

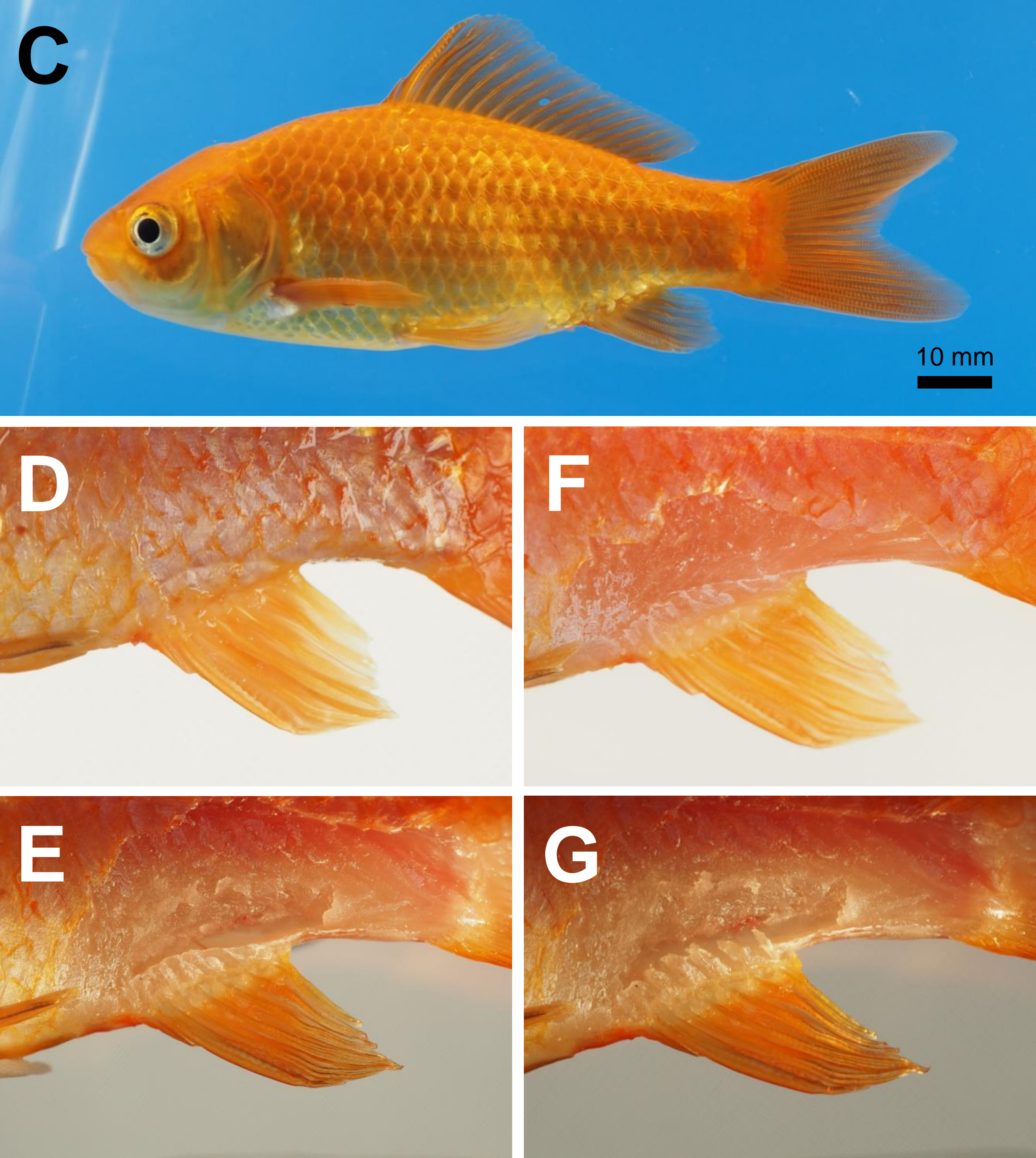

C
10 mm
D
F
E
G

### Supplementary_Figure_S3

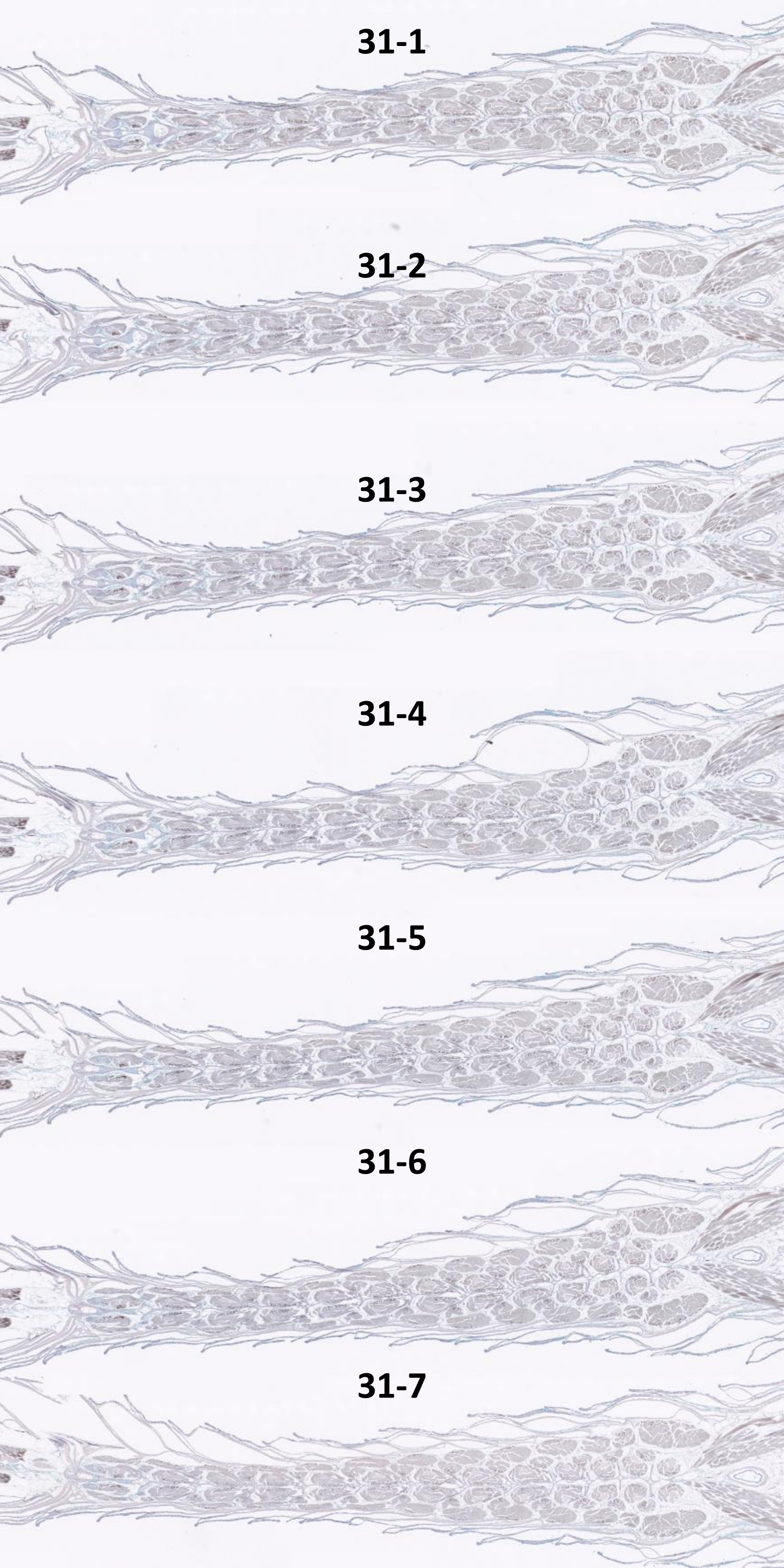
31-1
31-2
31-3
31-4
31-5
31-6
31-7

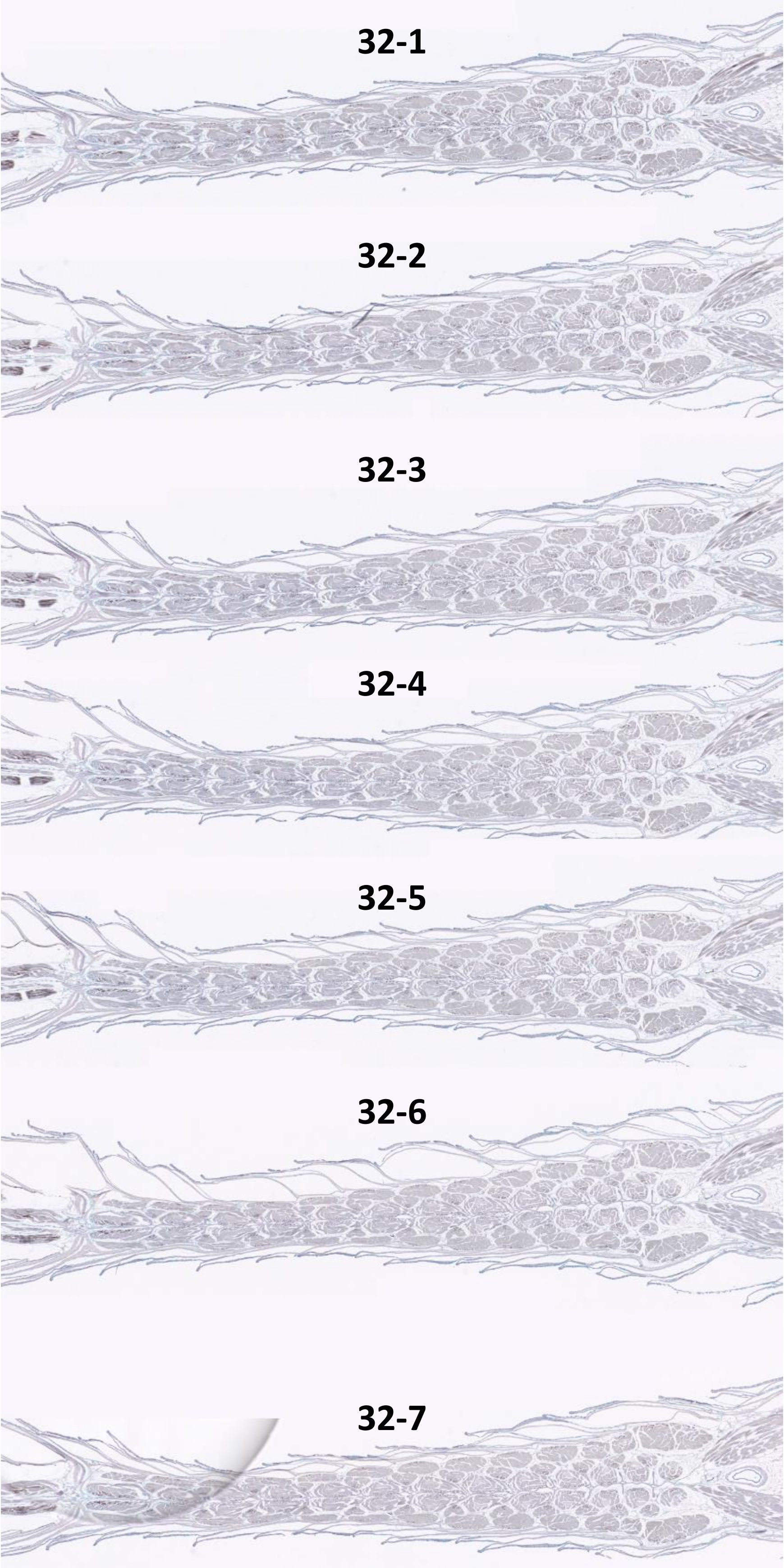
32-1
32-2
32-3
32-4
32-5
32-6
32-7

33-1

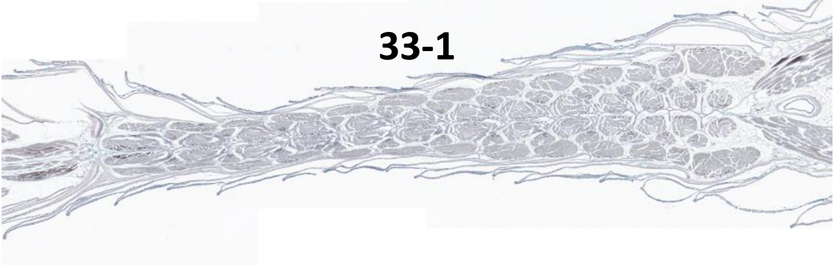

33-2

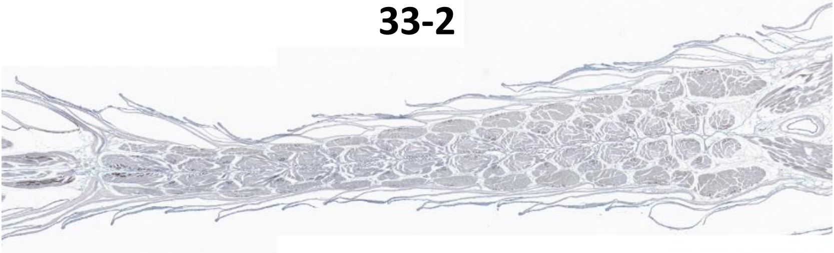

33-3

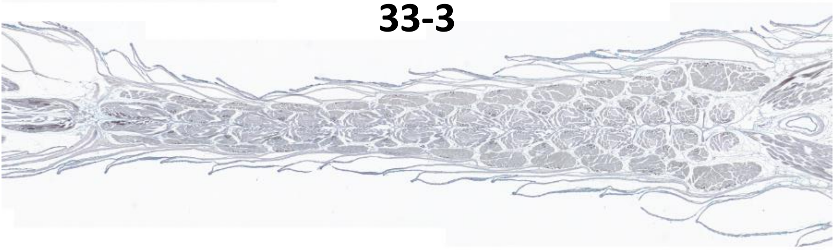

33-4

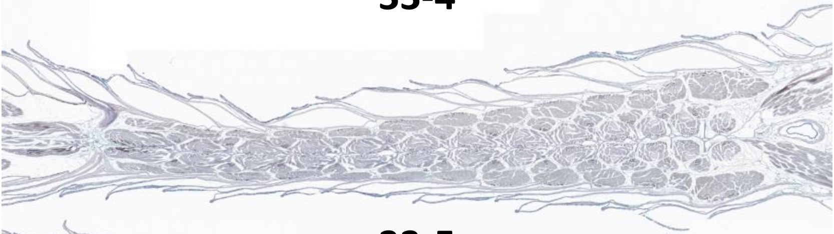

33-5

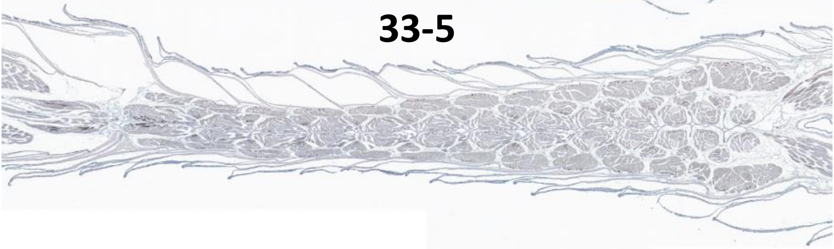

33-6

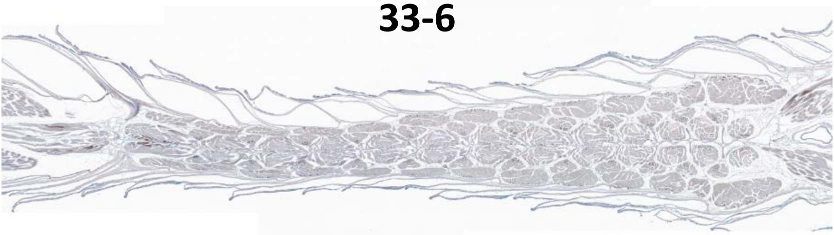

33-7

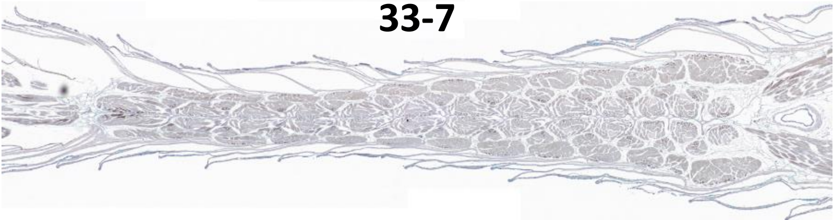

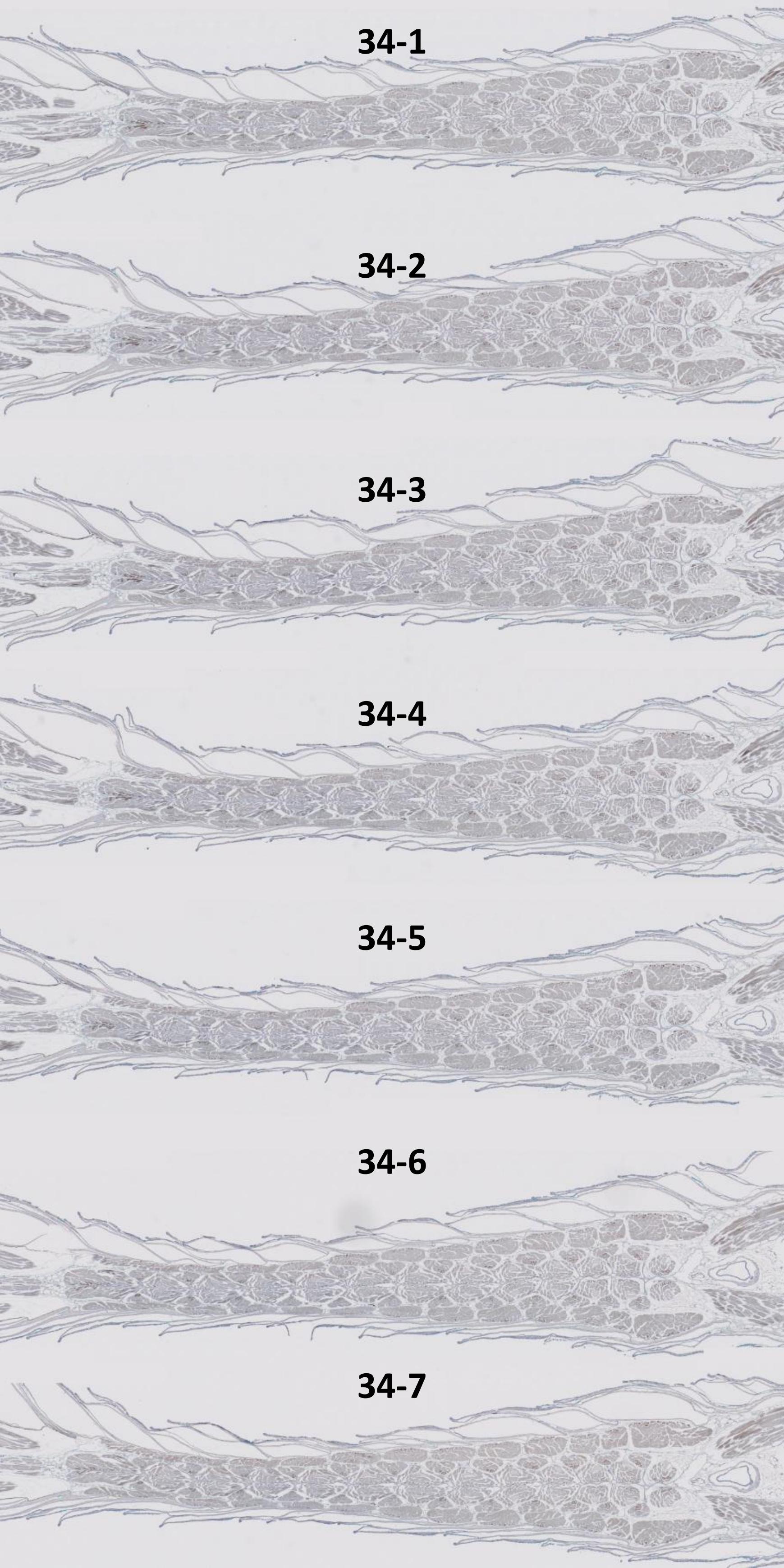

34-1
34-2
34-3
34-4
34-5
34-6
34-7

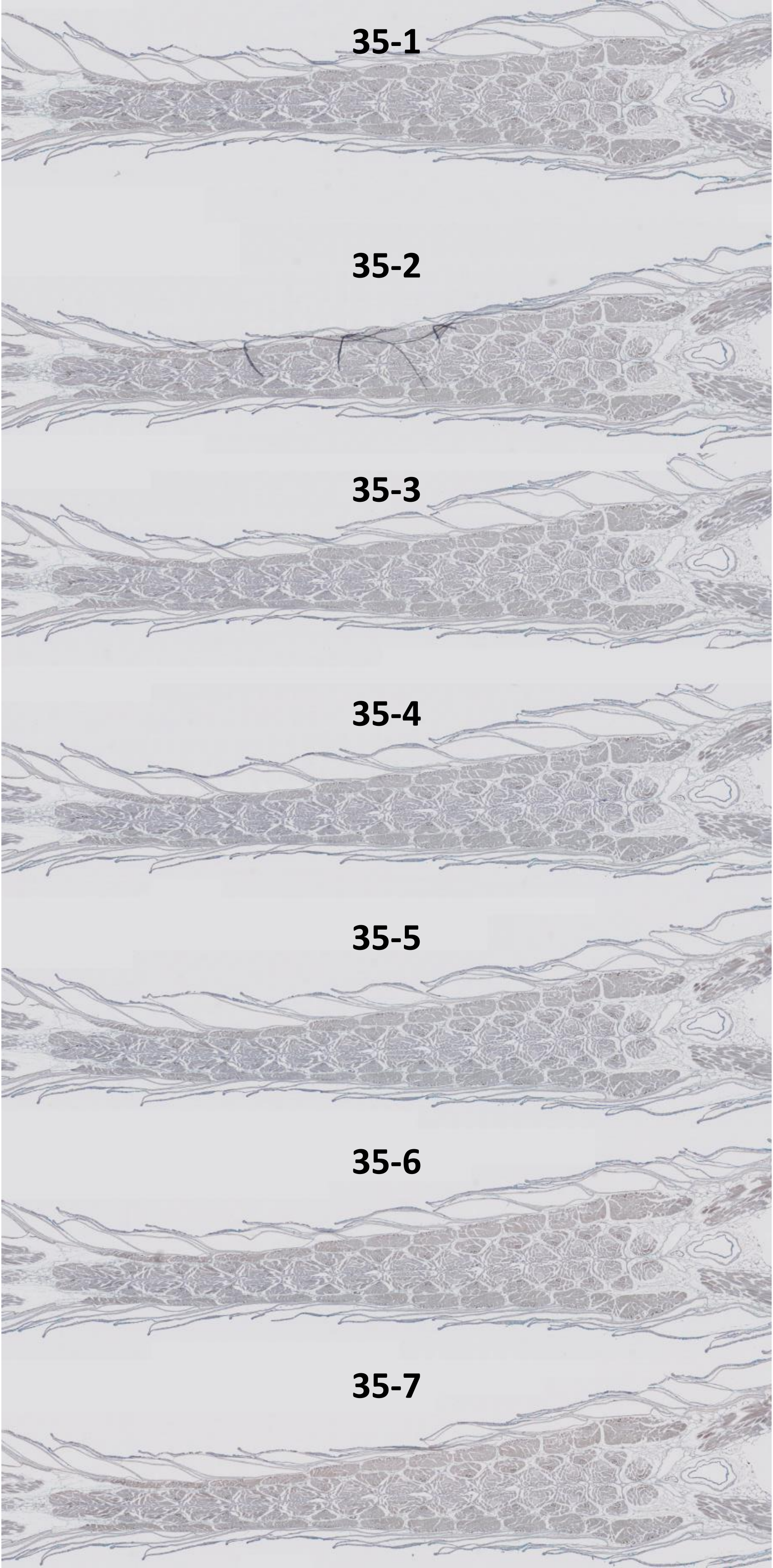

35-1
35-2
35-3
35-4
35-5
35-6
35-7

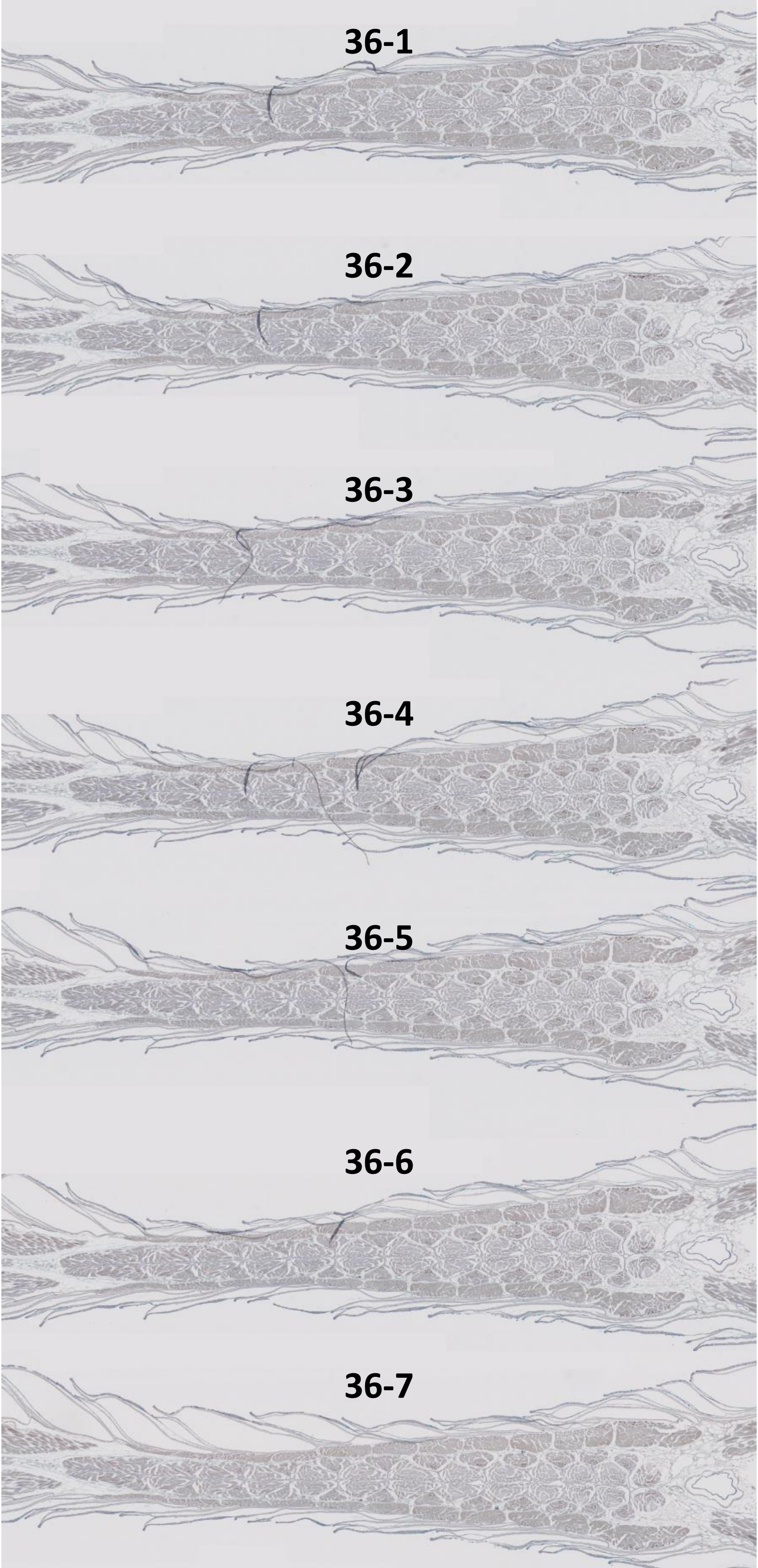

36-1
36-2
36-3
36-4
36-5
36-6
36-7

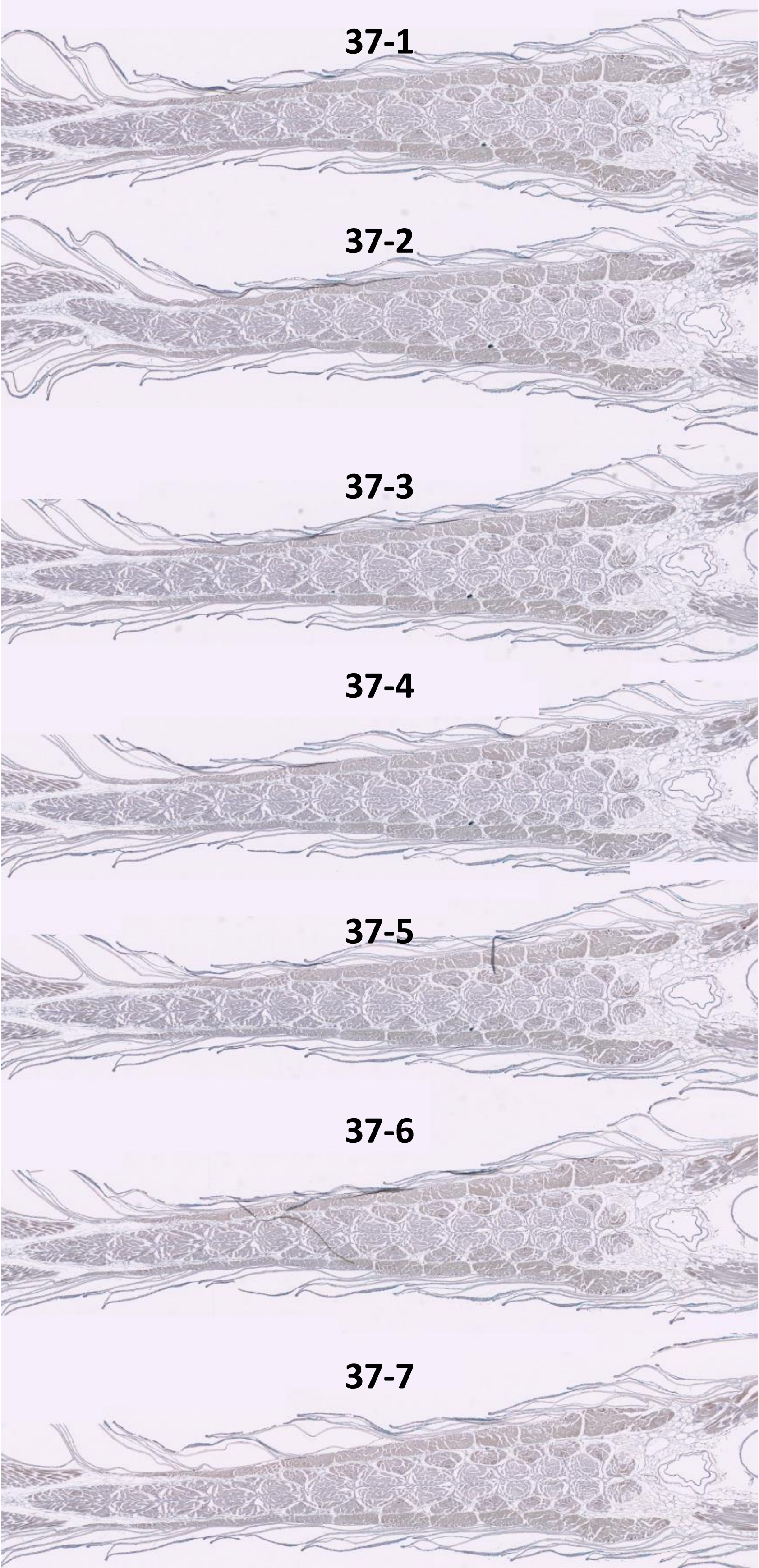

37-1
37-2
37-3
37-4
37-5
37-6
37-7

### Supplementary_Figure_S4

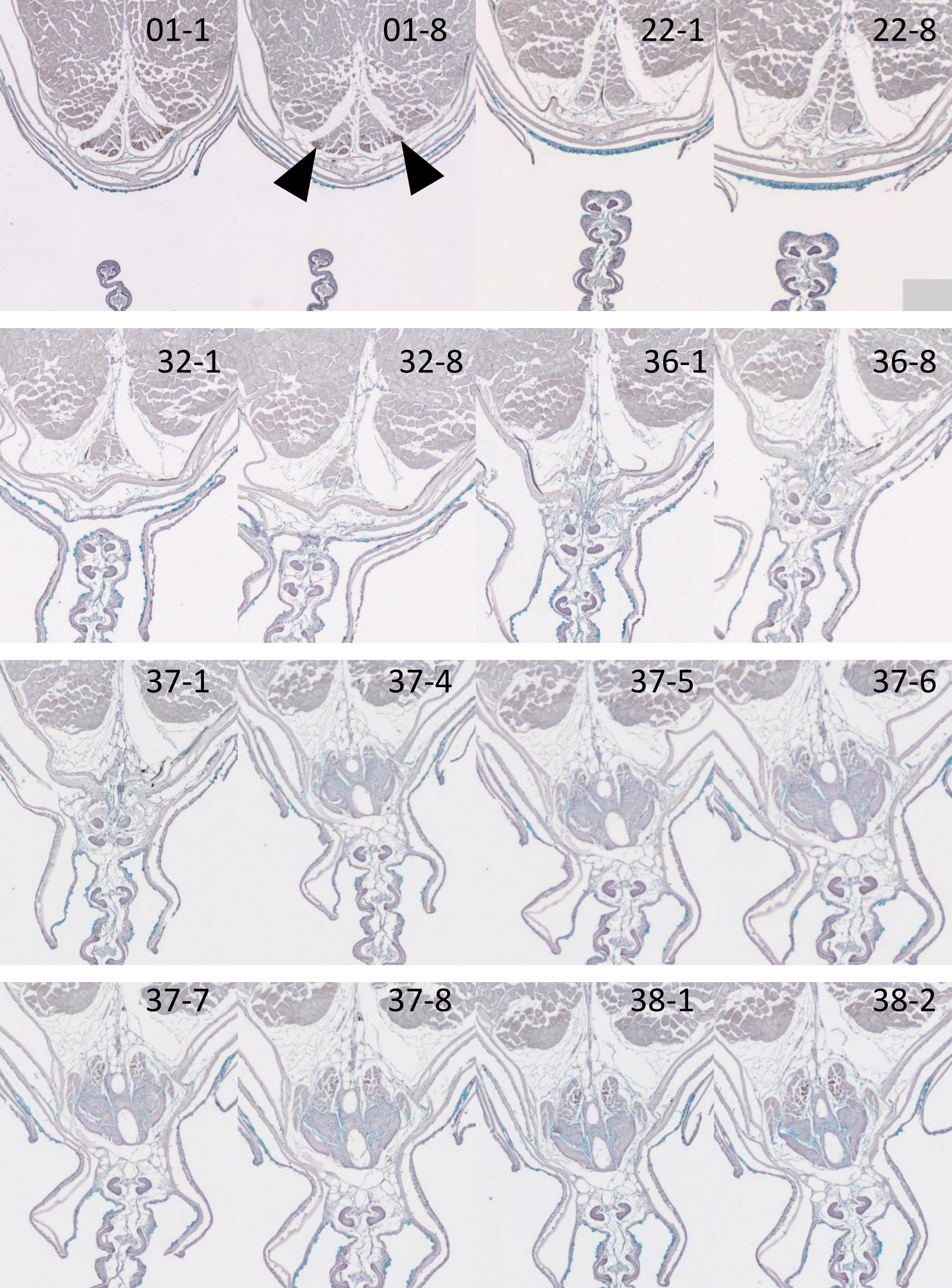

01-1
01-8
22-1
22-8
32-1
32-8
36-1
36-8
37-1
37-4
37-5
37-6
37-7
37-8
38-1
38-2

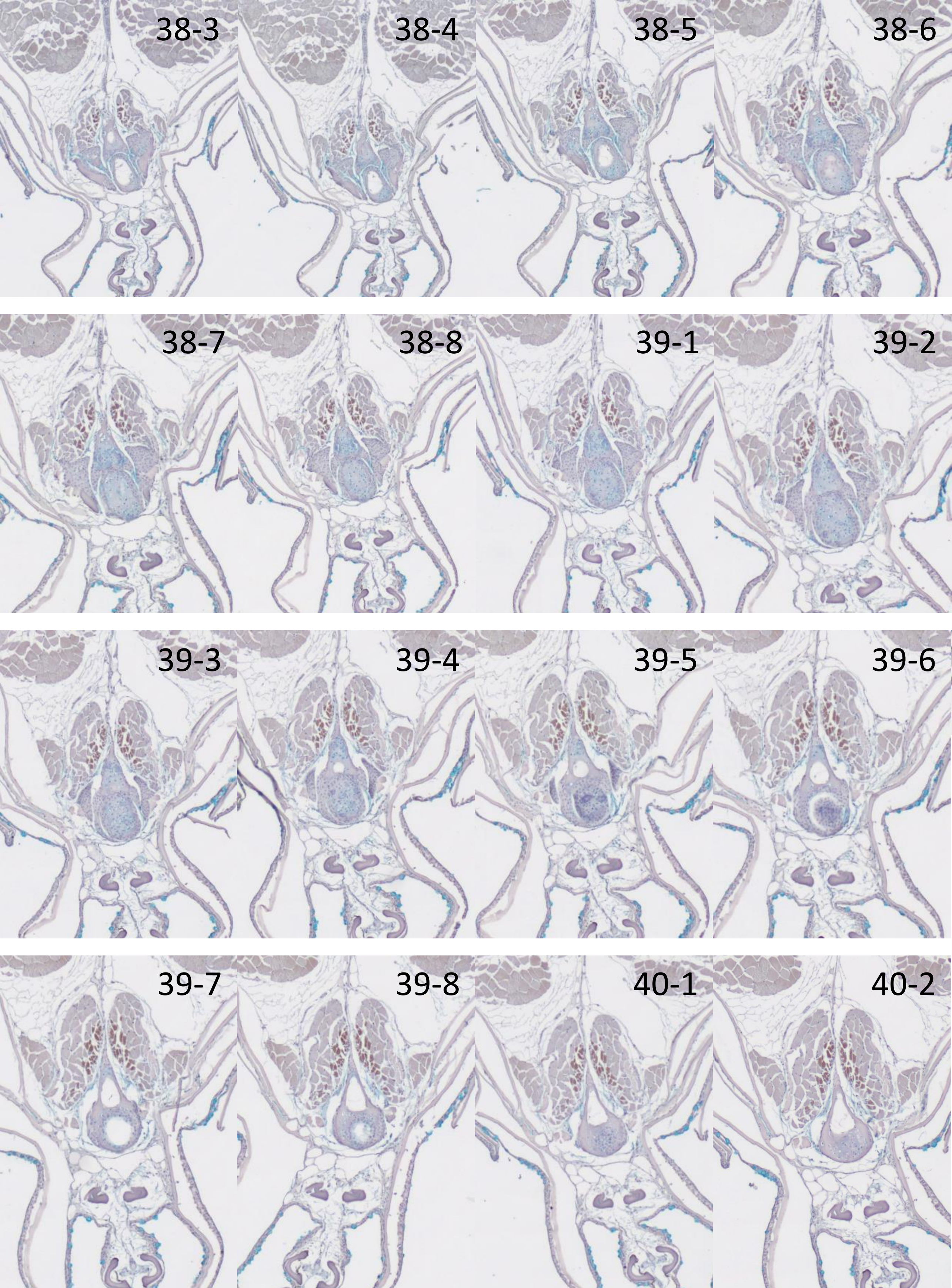

38-3
38-4
38-5
38-6
38-7
38-8
39-1
39-2
39-3
39-4
39-5
39-6
39-7
39-8
40-1
40-2

### Supplementary_Figure_S5

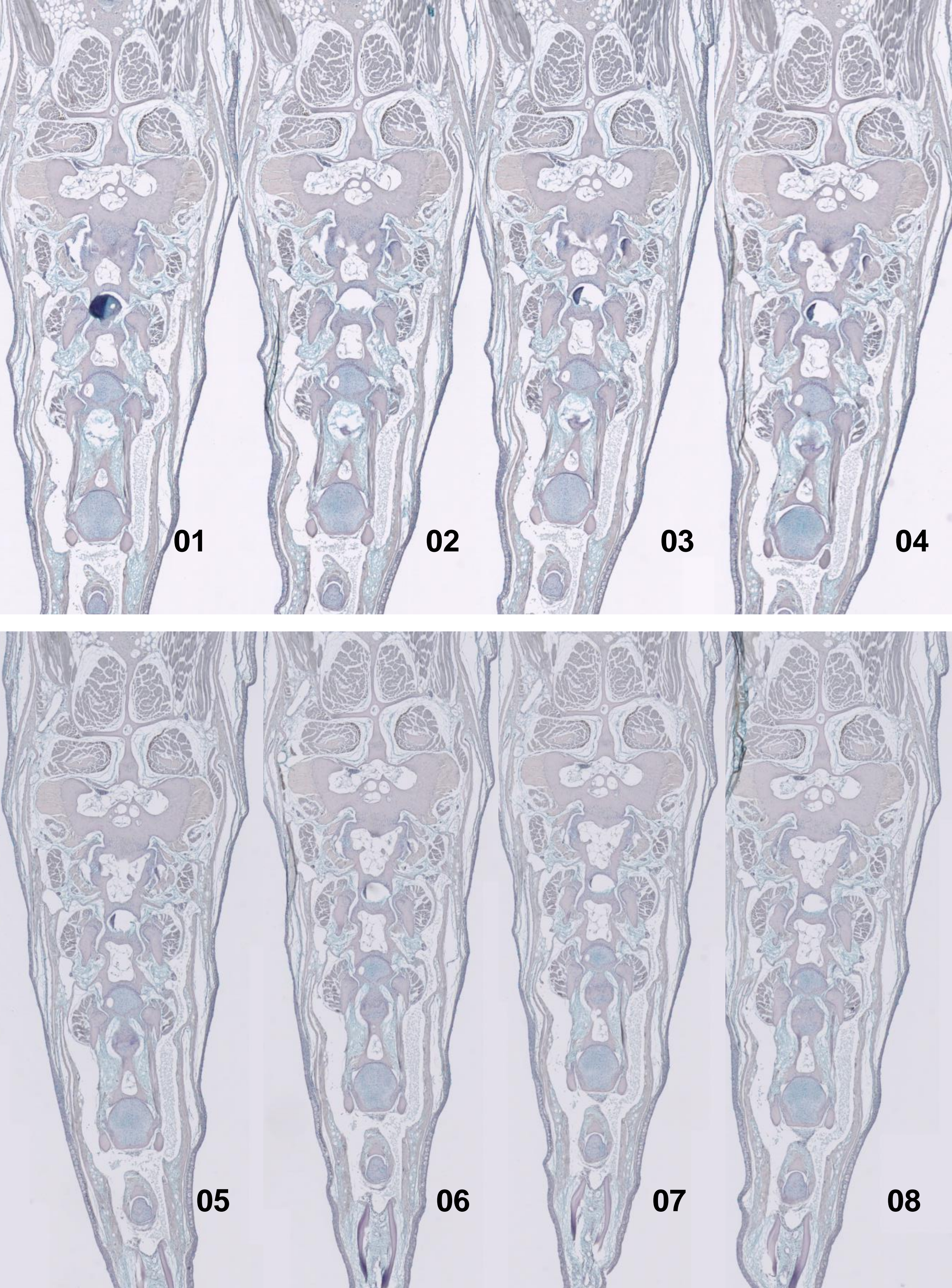
01
02
03
04
05
06
07
08

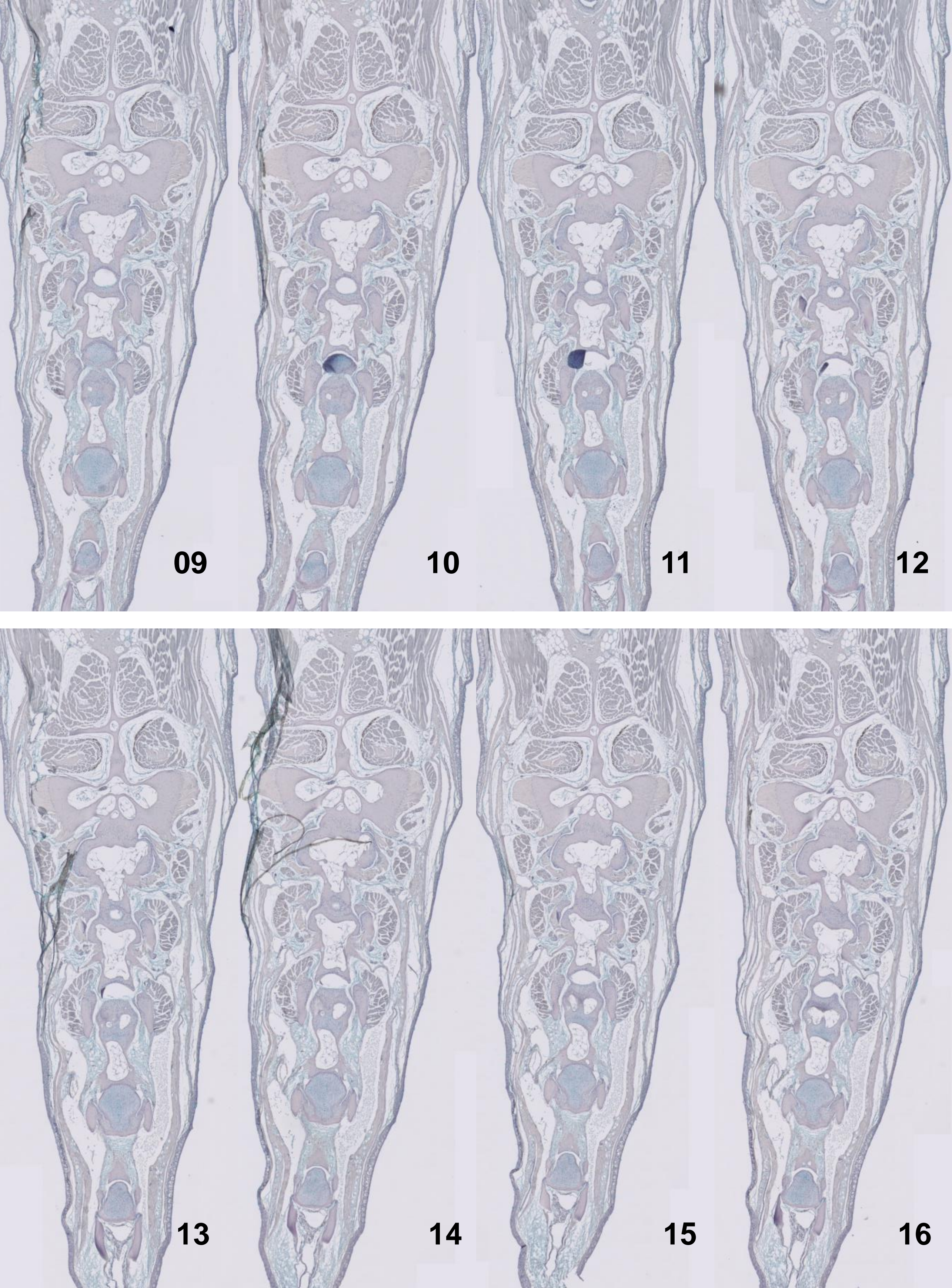

09
10
11
12
13
14
15
16

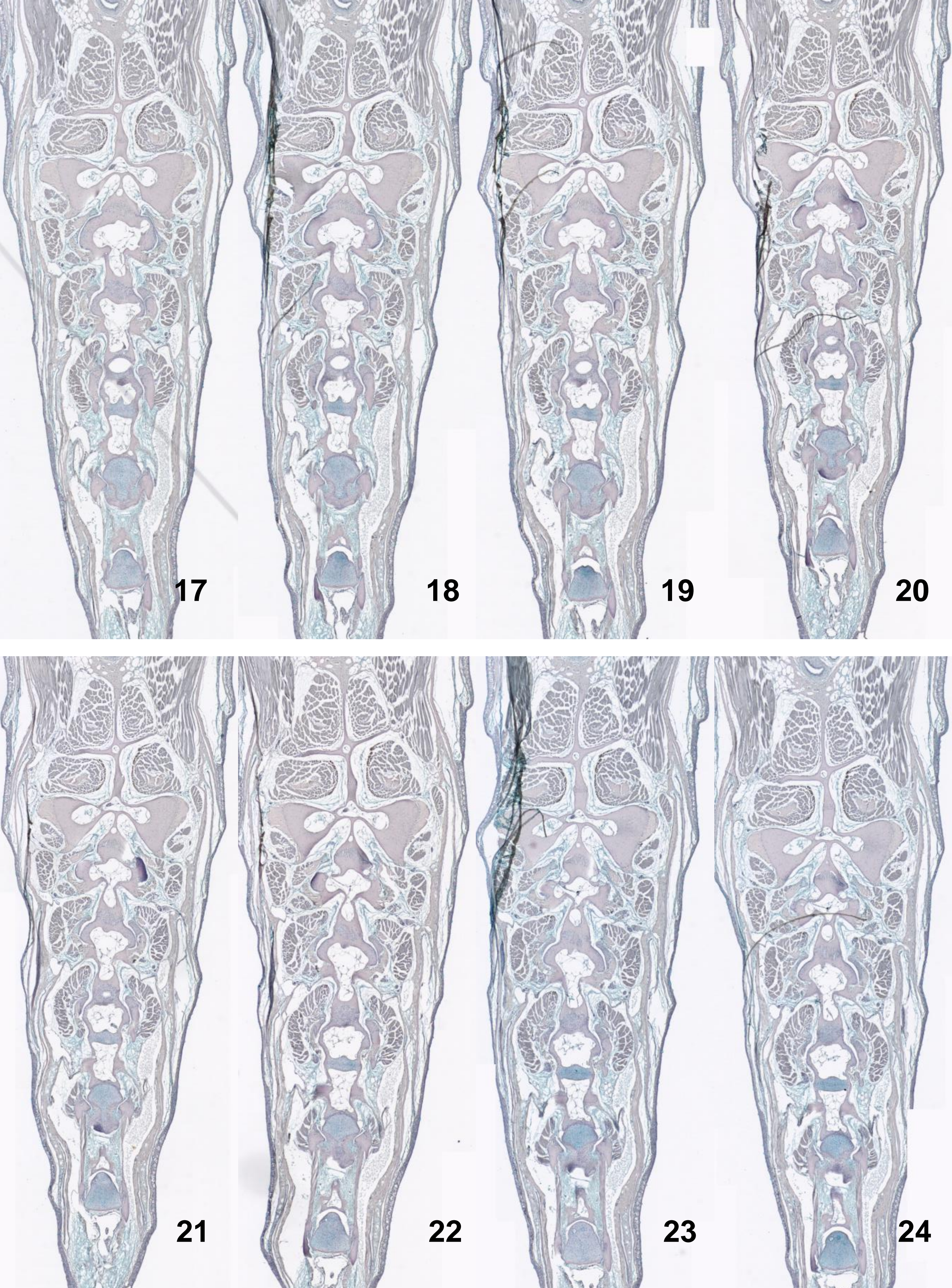

17
18
19
20
21
22
23
24

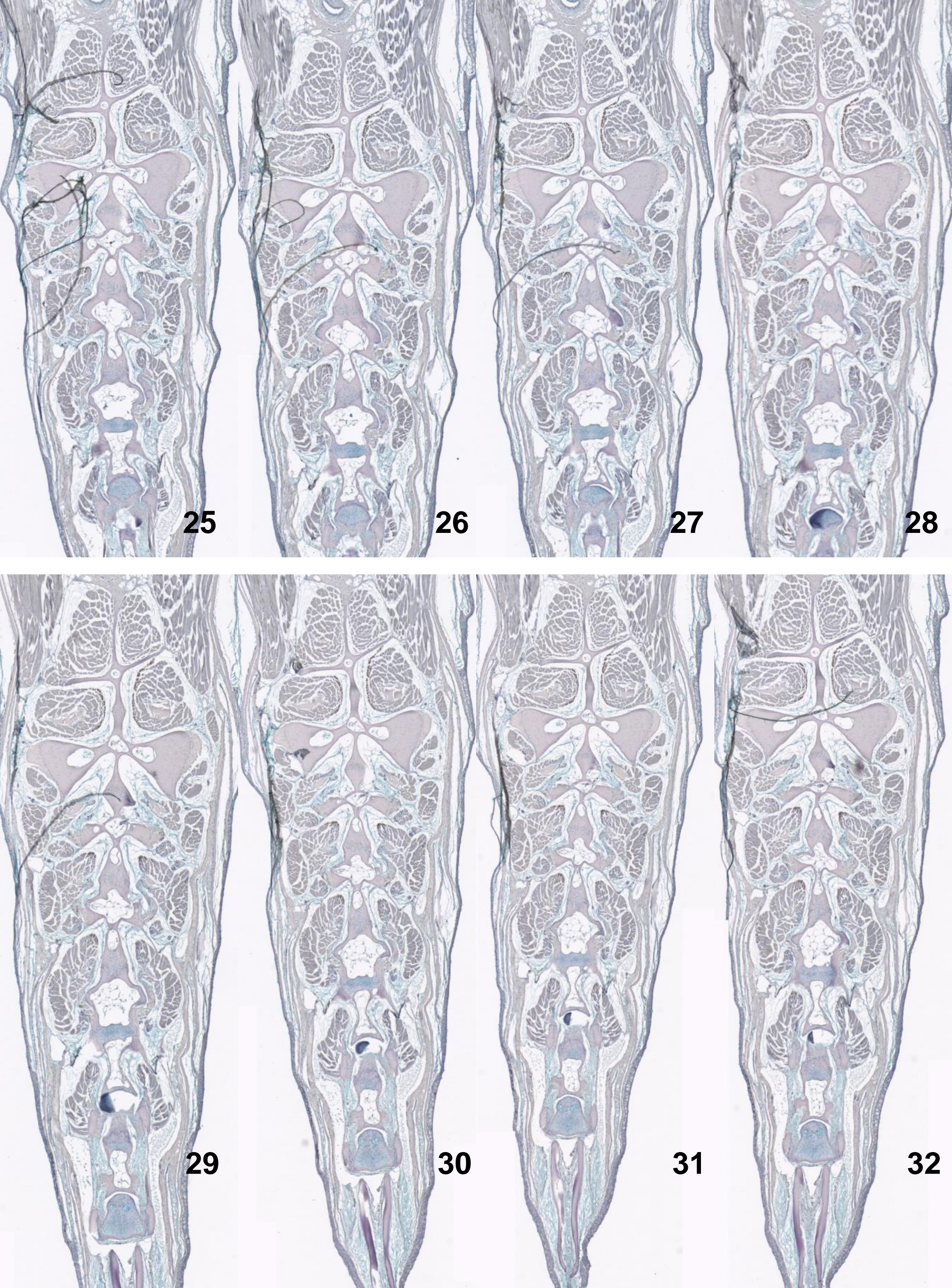

25
26
27
28
29
30
31
32

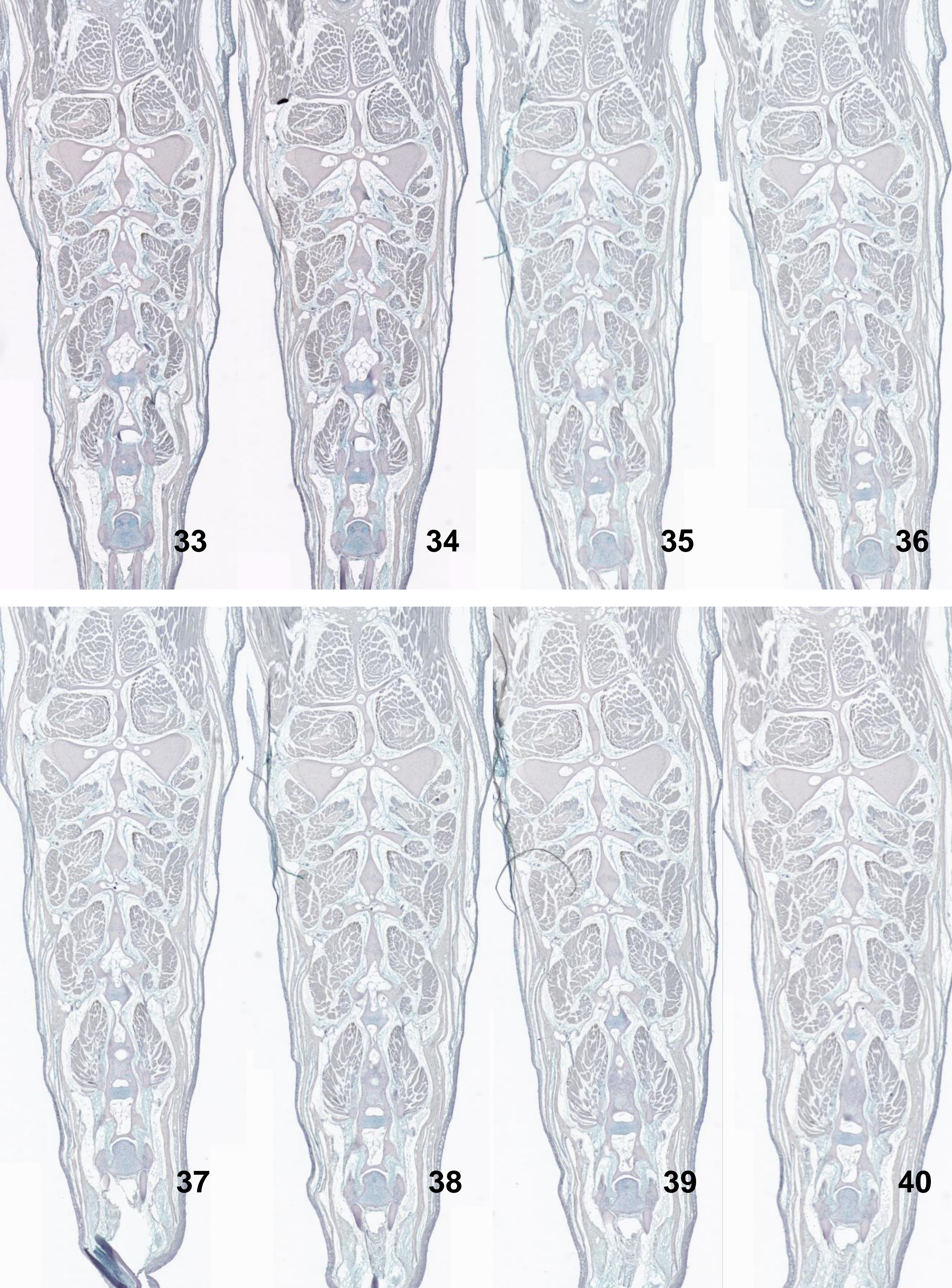

33
34
35
36
37
38
39
40

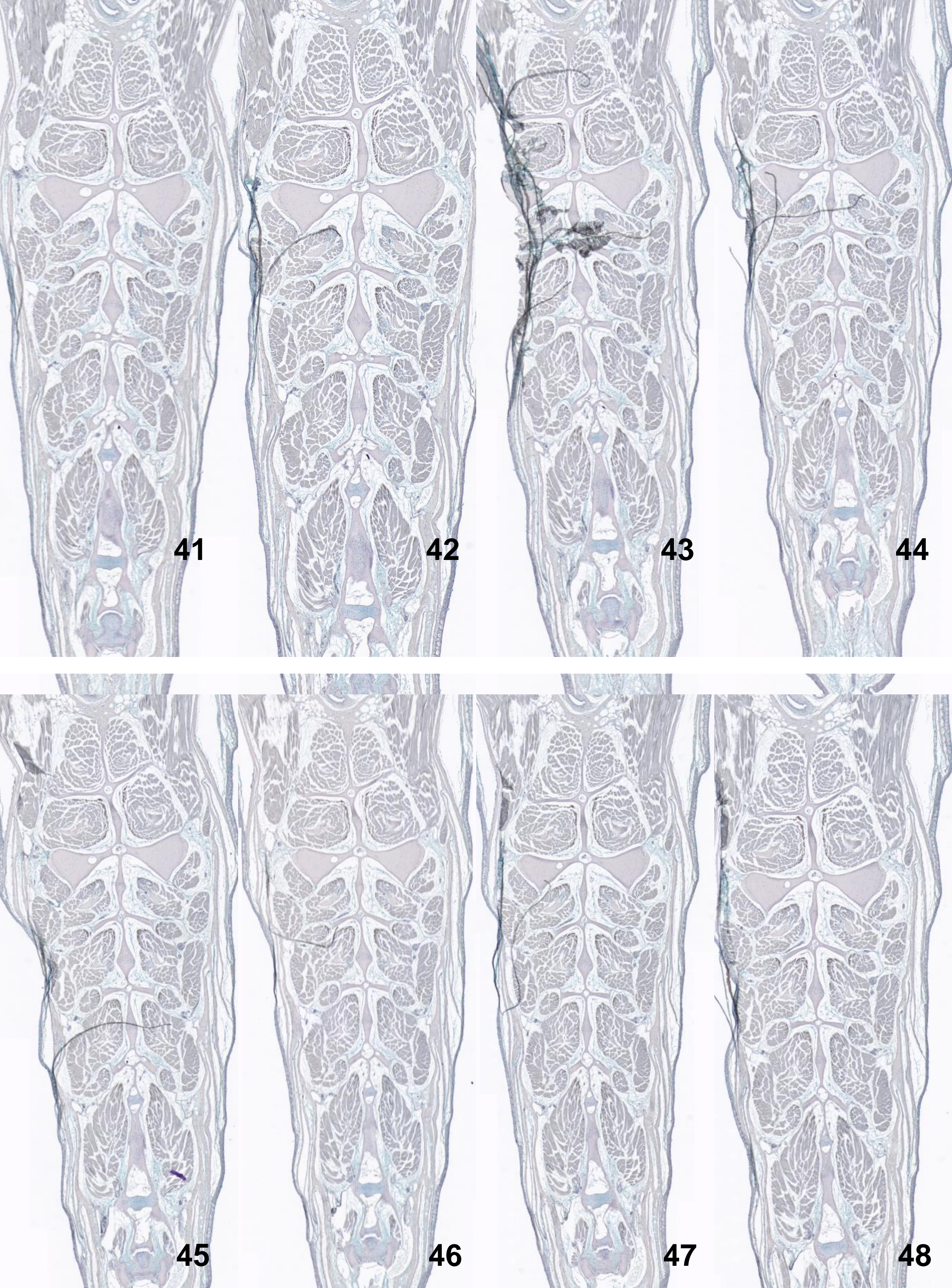

41
42
43
44
45
46
47
48

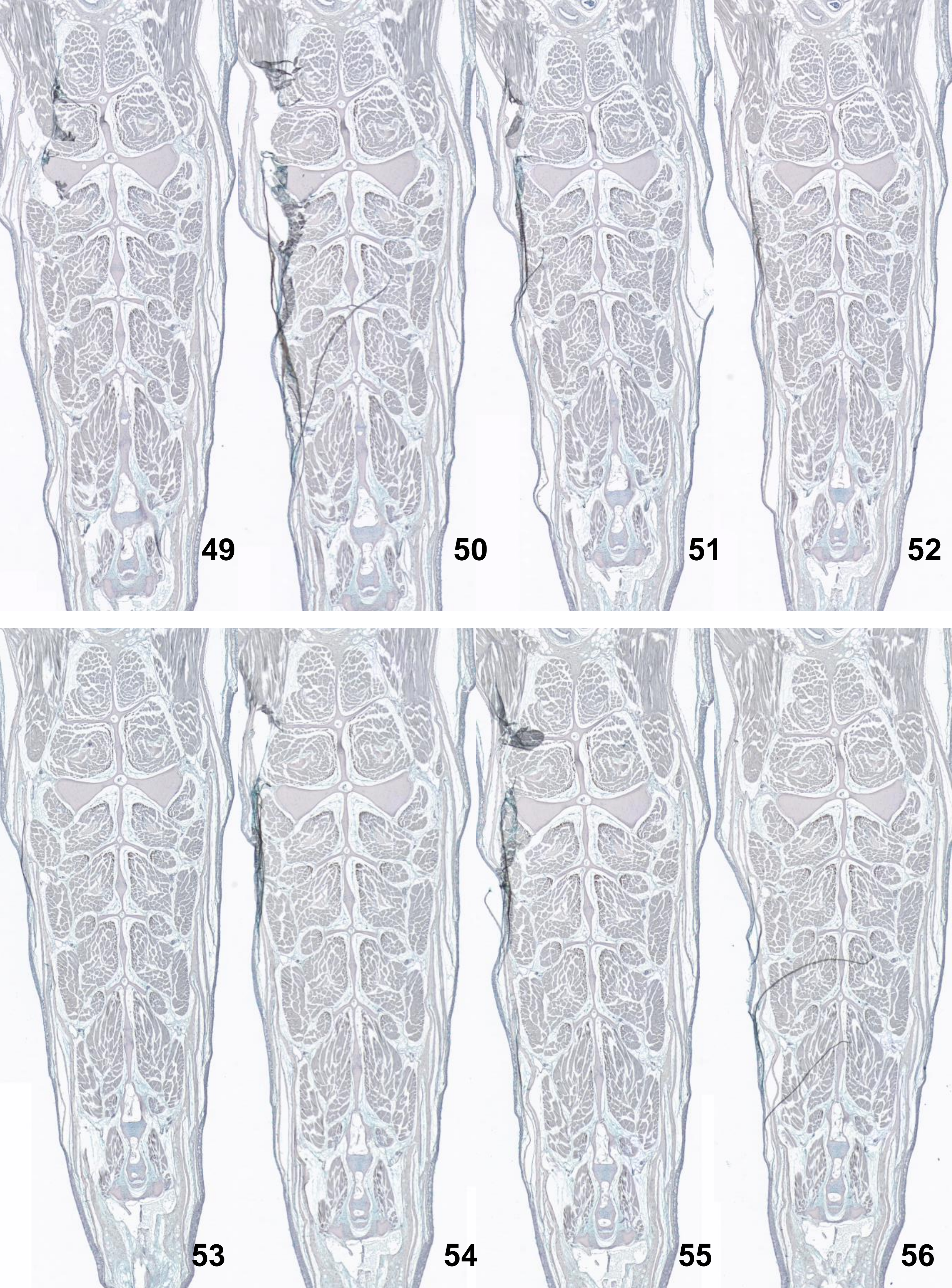

49
50
51
52
53
54
55
56

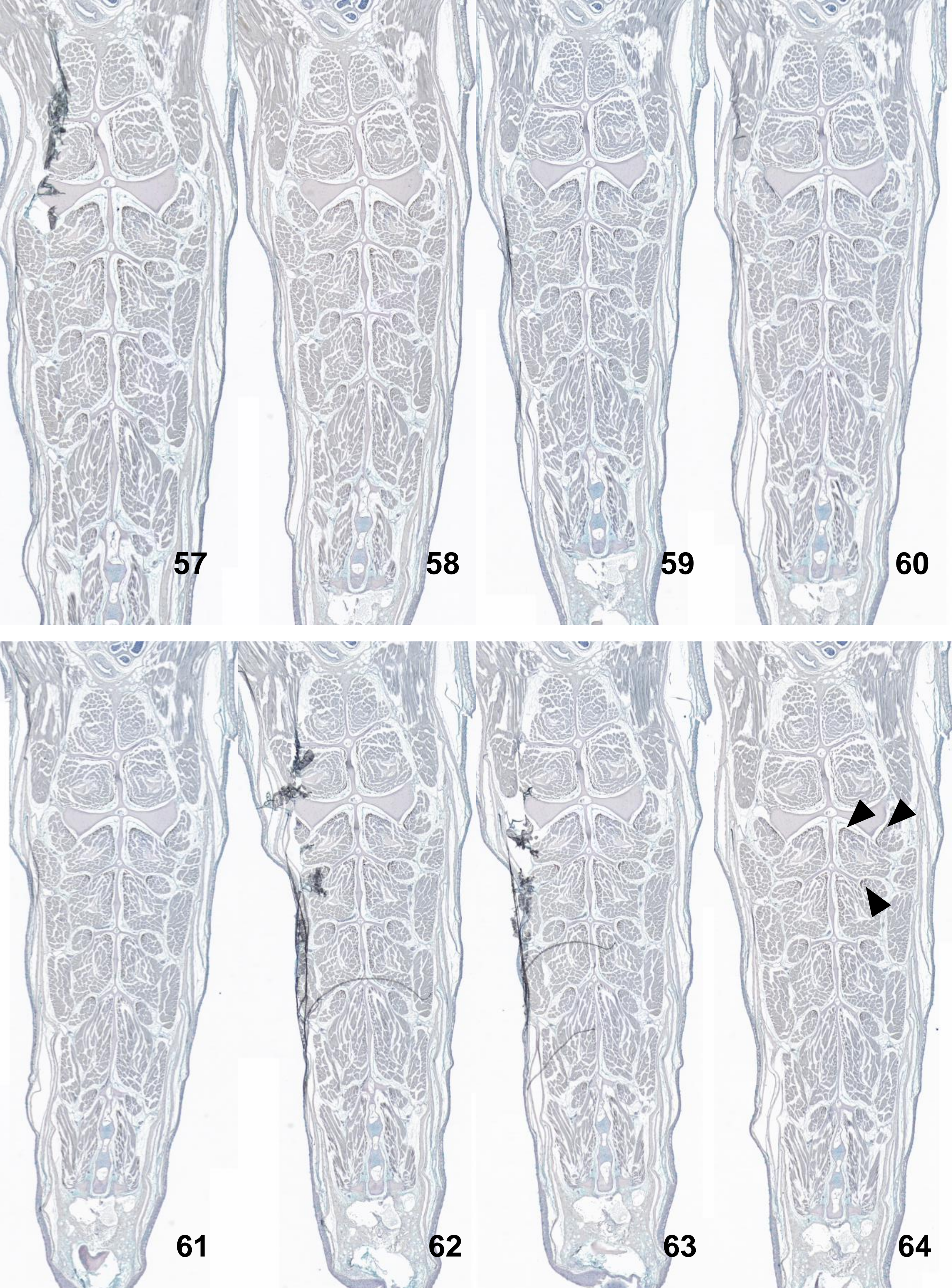

57
58
59
60
61
62
63
64

### Supplementary_Figure_S6

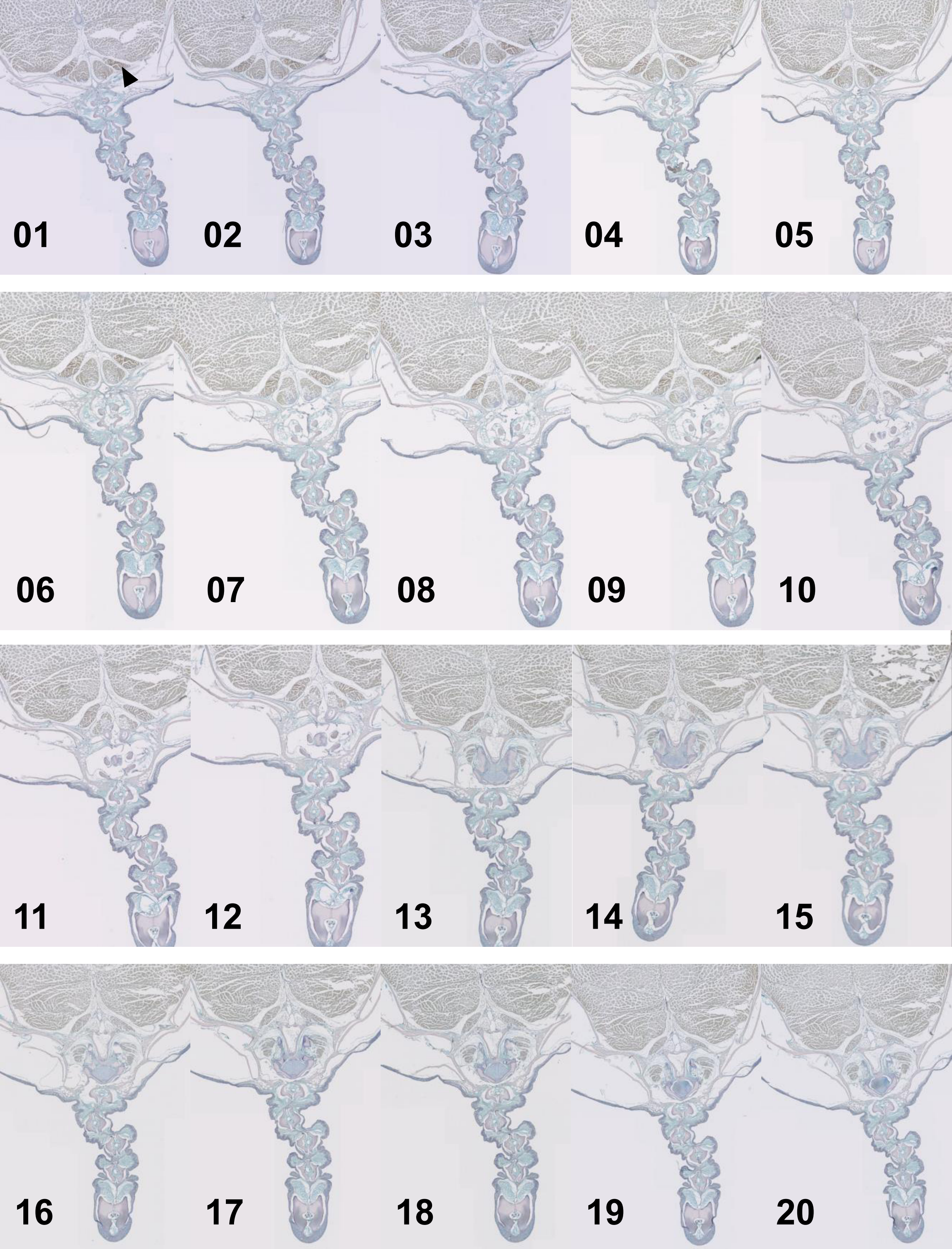

01
02
03
04
05
06
07
08
09
10
11
12
13
14
15
16
17
18
19
20

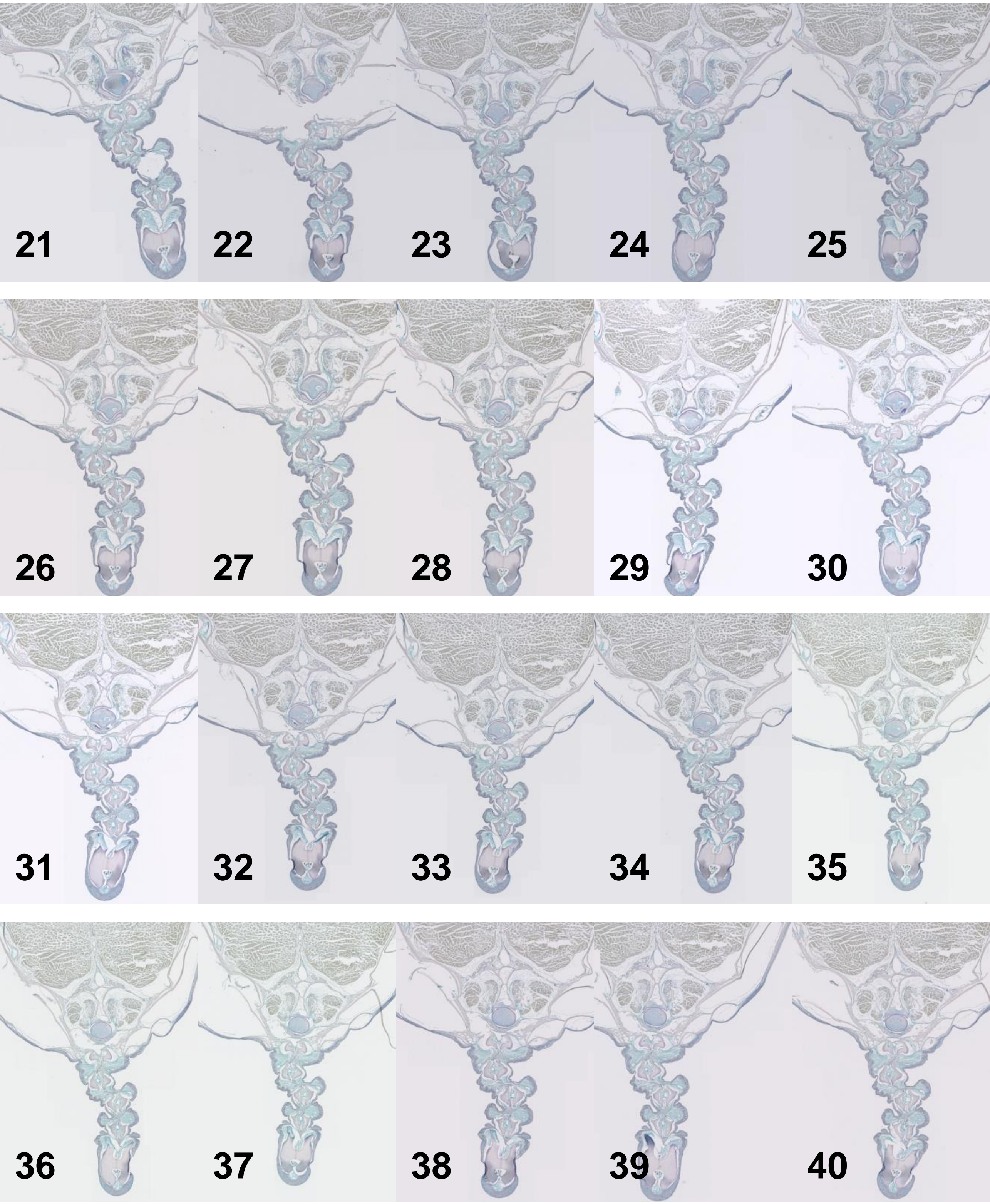

21
22
23
24
25
26
27
28
29
30
31
32
33
34
35
36
37
38
39
40

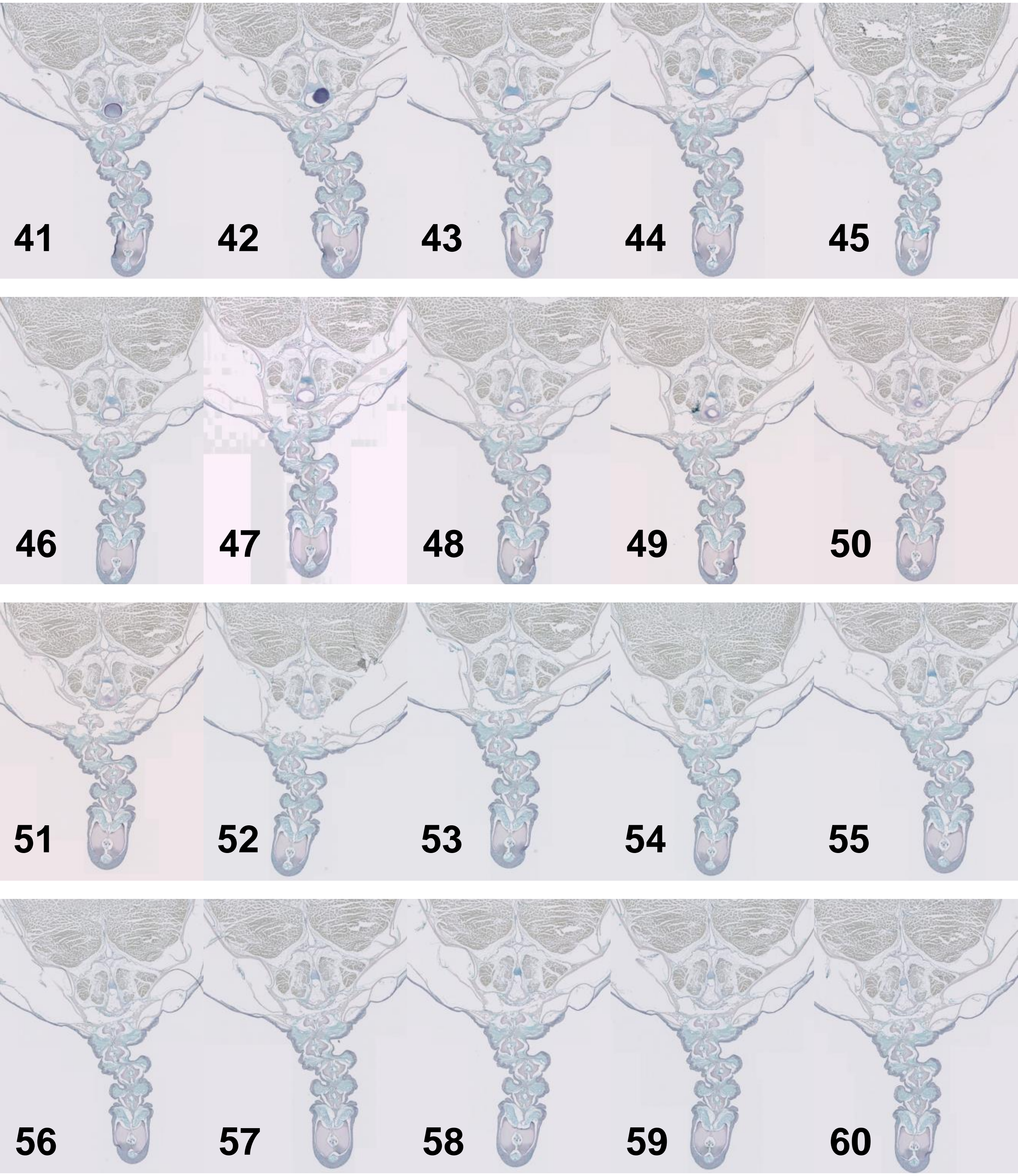

41
42
43
44
45
46
47
48
49
50
51
52
53
54
55
56
57
58
59
60
